# scVouch: Topology-Weighted Contrastive Learning for Auditable Rare Immune-Cell Transfer

**DOI:** 10.64898/2026.12.29.777311

**Authors:** Xiang Chen, Wenlu Guo, Zhiyi Xie, Min Li

**Author notes:** Corresponding author: Xiang Chen.

## Abstract

Rare immune-cell annotation across donors requires aligning unpaired transcriptomic and surface-protein profiles through imperfect antibody–gene correspondences. Under severe class imbalance, continuous anchor weighting changes both each cell’s total influence and the weight allocated to specific pairs. We introduce scVouch, a transductive framework that scores many-to-many diagonal-CCA anchors by bidirectional neighborhood overlap on fixed within-modality graphs and optimizes a weighted multi-positive contrastive loss that masks unsampled positives. Across six held-out Hao blood donors, scVouch-ST improved rare-class F1 by 5.91 percentage points over the donor-best external comparator (scVouch-ST macro-F1, +5.18 points; core scVouch rare-class F1, +4.95 points). In 17 independent Stephenson donors, core scVouch and scVouch-ST improved rare-class F1 by 4.59 and 4.67 points over the better MaxFuse configuration, with self-training adding 0.09 points. On identical retained anchors, continuous weighting beat uniform weights by 1.68 points; maximum-entropy reallocation preserving both endpoint totals improved rare-class F1 in all 17 donors (mean gain, 1.46 points), reproducing roughly 87% of the mean weighting gain, while the additional benefit of exact pairwise scoring remained unresolved. The 1.68-point weighting gain comprised 1.03 points from true-positive recovery and 0.65 from false-positive reduction. Protein-neighborhood separability tracked subtype F1 across blood and marrow, whereas plasma-cell anchor skew did not replicate. These findings motivate endpoint-preserving controls and subtype-resolved error audits in cross-modal immune annotation.

## I. Introduction

IDENTIFYING rare immune populations—such as conventional dendritic cells, plasmablasts, and hematopoietic progenitors—is central to immune monitoring, vaccine profiling, and translational cell-type phenotyping. CITE-seq jointly quantifies transcripts and surface antibody-derived tags (ADT) in single cells [1], [2], enabling a strict cross-donor transfer benchmark: hold out query donors as unlabeled ADT batches, withhold query RNA and labels, and measure which reference types below 2% frequency remain recoverable from protein profiles alone. Overall accuracy is dominated by abundant lineages and obscures stark subtype heterogeneity—some rare populations transfer reliably across donors, whereas others disappear entirely. This setting constitutes transductive alignment of unpaired modalities under severe class imbalance, with an imperfect antibody–gene bridge providing the initial cross-modal correspondence.

Aligning RNA and ADT profiles is difficult because surface protein abundance correlates only partially with corresponding gene expression, yielding many-to-many candidate matches. Mutual nearest neighbors (MNN) and Seurat anchor scoring provide foundational heuristics [3], [4], while MaxFuse iteratively smooths weakly linked features [5]. Other methods use regulatory priors, optimal transport, or feature maps [6]–[10], or contrastive and self-supervised objectives for RNA embeddings [11], paired graph integration [12], and unpaired transfer [13]–[17]. Yet under genuinely ambiguous correspondences [18], [19], existing comparisons often alter anchor selection, edge weights, and representation learning simultaneously. Even on fixed anchors, continuous weighting changes each cell’s total contribution alongside the allocation of weight among its candidate matches, so improved annotation alone cannot establish whether precise pairwise scoring is necessary.

We make three contributions. First, we introduce scVouch for transductive RNA-to-ADT transfer, extending mapped-neighborhood consistency [20] on fixed cosine *k*-NN graphs to many-to-many diagonal canonical correlation analysis (CCA) MNN anchors with a weighted unique-cell multi-positive InfoNCE loss masking unsampled positives (core scVouch uses labels only at readout; scVouch-ST adds confidence-gated prototype self-training). Second, matched-edge controls separate anchor ranking, endpoint weight totals, and exact pairwise allocation on identical graphs and sampling trajectories, showing that preserving endpoint totals reproduces roughly 87% of the mean weighting gain. Third, we decompose rare-class F1 (Rare-F1) shifts into true-positive and false-positive contributions, audit zero-hit gaps, and test cross-tissue replication in blood [2], [21] and marrow [22], finding consistent separability tracking alongside study-specific plasma-cell anchor destinations.

## II. Materials and Methods

### A. Transductive RNA–ADT Alignment and Anchor Scoring

Given a labeled reference RNA count matrix *X* with labels *y*_*X*_ and an unlabeled query ADT count matrix *Y* from a different donor without cell-level pairings, each transductive fit observes the full query ADT batch, builds graphs from scratch, trains both encoders, and predicts query labels without touching query RNA or annotations (Fig. 1).

**Fig. 1.**
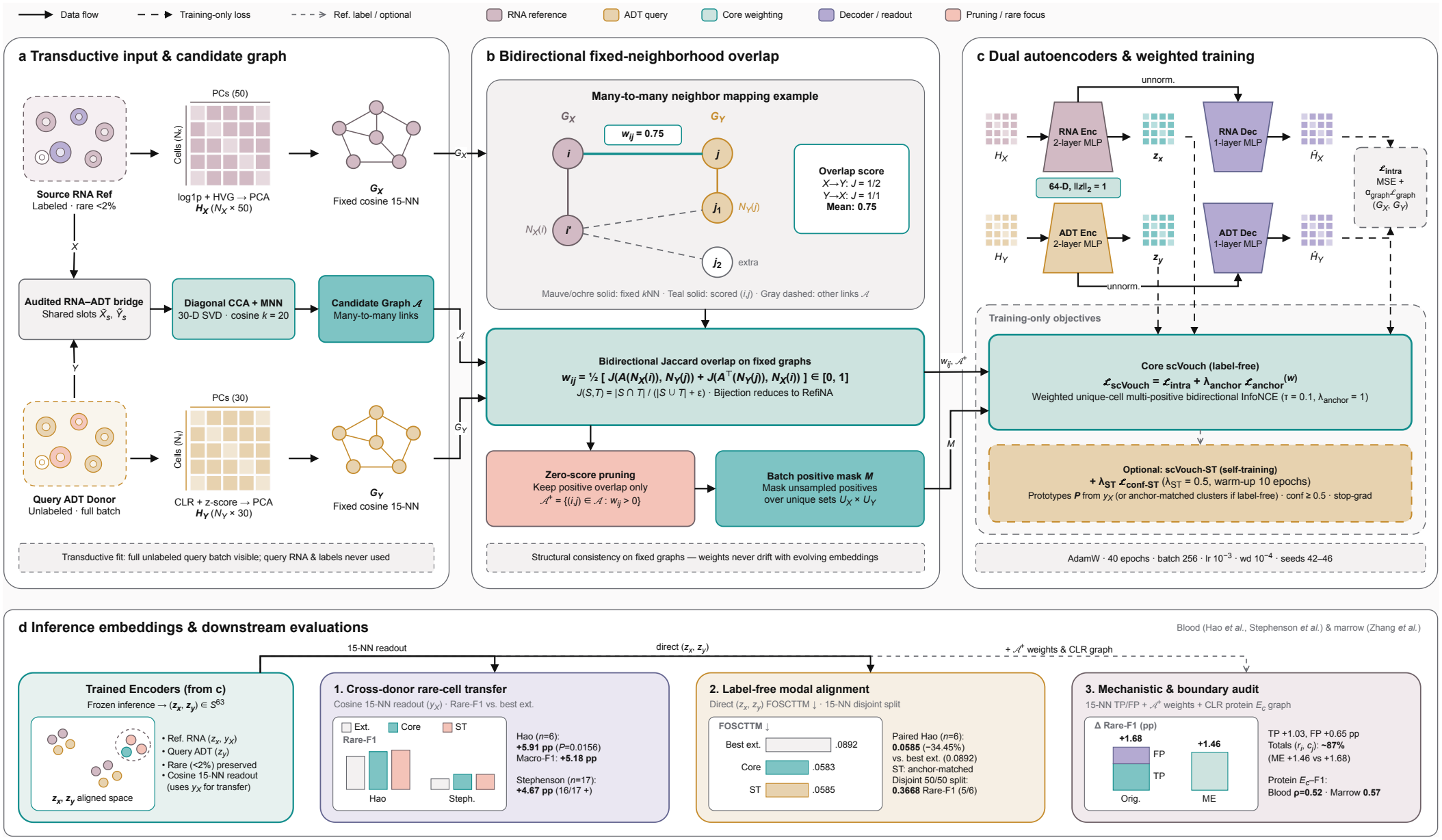
Overview of scVouch and its downstream evaluation. (a) RNA reference and unlabeled query ADT profiles define separate fixed cosine 15-NN graphs (*G*_*X*_, *G*_*Y*_), while an audited antibody-to-gene bridge and diagonal CCA with mutual nearest neighbors (*k* = 20) produce a many-to-many candidate anchor graph *A*. (b) Each candidate edge is scored by mean bidirectional Jaccard overlap between mapped fixed neighborhoods; zero-score edges are pruned to form *A*^+^, and batch positive mask M excludes unsampled known links from negative denominators. (c) Dual MLP autoencoders reconstruct PCA inputs from unnormalized 64-D latents and map normalized embeddings (z_*x*_, z_*y*_) onto a shared unit hypersphere. Core scVouch learns without class labels via reconstruction, fixed-graph smoothness, and weighted unique-cell multi-positive bidirectional InfoNCE; optional scVouch-ST adds confidence-gated prototype self-training using *y*_*X*_ (or anchor-matched clusters in label-free within-donor alignment). (d) Frozen encoders yield (z_*x*_, z_*y*_) for classification evaluations (cross-donor transfer, disjoint-split transfer, and TP/FP decomposition) using a unified cosine 15-NN readout, paired FOSCTTM directly on embeddings, endpoint-total controls on anchor weights, and protein-neighborhood separability *E*_*c*_ on a separate CLR 15-NN graph.

Each modality defines two representations. For fixed within-modality graphs, RNA counts are normalized per cell to 10^4^, transformed via log(1 + *x*), and reduced on the union of top 2,000 variable genes and bridge genes to 50 principal components **H**_*X*_. For *P* antibodies, ADT counts undergo Seurat-style centered log-ratio (CLR) transformation, 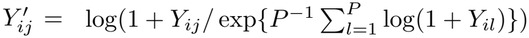, column standardization, and exact full singular value decomposition (SVD) to 30 components **H**_*Y*_. Directed cosine 15-NN graphs (excluding self-loops) on **H**_*X*_ and **H**_*Y*_ stay fixed throughout training.

For candidate cross-modal links, antibodies sharing identical target-gene tuples in an audited antibody-to-gene bridge table are averaged (standardized) into one shared slot; corresponding RNA log-normalized genes are averaged equally. Column-standardizing both yields 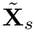 and 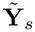 A 30-component truncated SVD of 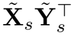 followed by row-wise *l*_2_ normalization defines a diagonal-CCA projection; mutual cosine nearest neighbors (*k* = 20) form candidate anchor set *A*, permitting many-to-many links.

Let binary matrix **A** represent *A* with node neighborhoods *N*_*X*_ (*i*) and *N*_*Y*_ (*j*). Define one-step mapped sets *A*(*S*) = {*v* | ∃*u* ∈ *S*, (*u, v*) ∈ *A*} and *A*^⊤^(*T*) = {*u* | ∃*v* ∈ *T*, (*u, v*) ∈ *A*} (computed by binarizing **G**_*X*_ **A** and **G**_*Y*_ **A**^⊤^). Each candidate edge (*i, j*) ∈ *A* receives the mean bidirectional mapped-neighborhood Jaccard overlap:

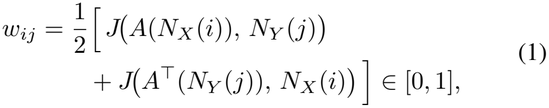

where *J* (*S, T*) = |*S* ⋂ *T*| */*(|*S* ⋃ *T*| + *ε*) and *ε* = 10^−8^. Only *A*^+^ = {(*i, j*) ∈ *A* : *w*_*ij*_ *>* 0} enters training. This statistic quantifies structural neighborhood agreement, not the probability of sharing a cell type. When **A** is a bijection, both terms coincide, recovering RefiNA’s local matched-neighborhood consistency [20]. On many-to-many graphs they can diverge: if one RNA neighbor maps to two ADT cells (one in *N*_*Y*_ (*j*)) and the reverse map recovers the RNA neighbor exactly, the two terms are 1*/*2 and 1, averaging to 0.75.

### B. Weighted Contrastive Representation Learning

At each step, a mini-batch *B*_*A*_ is sampled uniformly without replacement from *A*^+^, yielding unique endpoints *U*_*X*_, *U*_*Y*_. Treating unsampled cross-modal partners as negatives would penalize other candidate matches; the mask **M** induced by *A*^+^ over *U*_*X*_ × *U*_*Y*_ prevents these known-anchor conflicts, though not all biological false negatives. Writing *l*_*uv*_ for cosine similarity divided by 0.1 (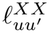 within RNA), the forward loss on (*u, v*) ∈ *B*_*A*_ is

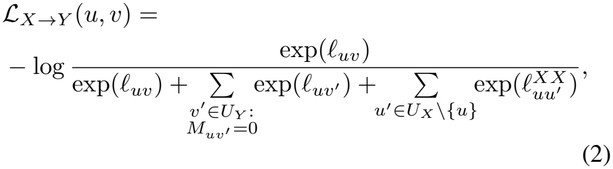

with ℒ_*Y* →*X*_ (*u, v*) defined symmetrically. Edge losses are weighted by *w*_*uv*_:

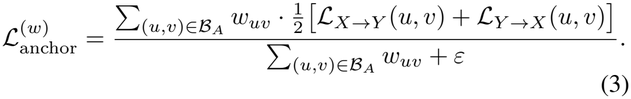

Each branch uses a two-hidden-layer MLP encoder (`Linear(256)--LayerNorm--GELU`, `Dropout=0.1` after layer 1) producing *d*_*z*_ = 64-D *l*_2_-normalized embeddings (**z**_*x*_, **z**_*y*_) and a single-hidden-layer decoder reconstructing PCA inputs from unnormalized latents. On uniformly sampled intra-modal mini-batches (*B*_*X*_, *B*_*Y*_), with *α*_graph_ = 0.25 and 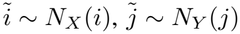,

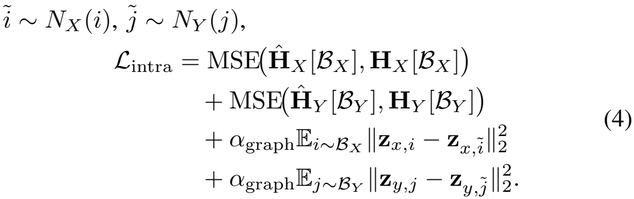

Core scVouch minimizes (λ_anchor_ = 1)

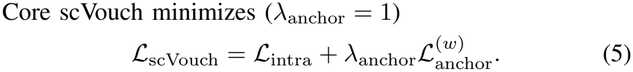

#### Source-prototype self-training (scVouch-ST)

scVouch-ST adds 0.5ℒ_conf-ST_ to (5). After warm-up (*T*_warm_ = round(0.25*E*) = 10 epochs), *C* unit-norm source prototypes 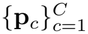 are initialized in evaluation mode from *y*_*X*_ and updated per step with frequency-adaptive momentum in [0.85, 0.95] (slower for rarer types). For query ADT cells, posteriors 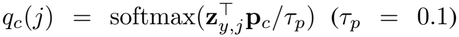 give *ĉ*_*j*_ = arg max_*c*_ *q*_*c*_(*j*) and *s*_*j*_ = max_*c*_ *q*_*c*_(*j*). Over *K* = {*j* : *s*_*j*_ ≥ 0.5},

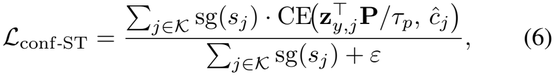

where sg stops gradients (zero if *K* = ∅) and predictions use pre-update prototypes. Both models train with AdamW (40 epochs, batch 256, lr 10^−3^, weight decay 10^−4^, gradient clip 5, seeds 42–46).

#### C. Cohorts, Baselines, and Controlled Audits

##### Held-out blood benchmark

Day 0 PBMC CITE-seq data from Hao *et al*. [2] (`GSE164378`) split two development donors (5,000 RNA cells each) from six held-out query donors (29,698 ADT cells), using multimodal Level-2 labels and an audited 204/228 antibody-to-gene bridge. scVouch-ST was prespecified primary; core scVouch ran concurrently. Post-unblinding reciprocal swaps between the two development donors evaluated recent contrastive baselines and fixed-edge ablations (20 reference rare types; 19 and 20 present in query).

##### Independent multicenter blood validation

Healthy controls from Stephenson *et al*. [21] (`E-MTAB-10026`) used two Newcastle RNA reference donors (5,000 cells) and 17 filtered query donors (8 Newcastle, 9 Cambridge; 58,698 cells), `full_clustering` labels, and 188 non-control antibodies (170 mapped to 168 shared slots). Training settings were unchanged; the primary comparison contrasted scVouch-ST against the better of two MaxFuse configurations per donor.

##### Independent bone marrow replication

Four healthy donors from Zhang *et al*. [22] (`GSE245108`), restricted to unenriched nucleated-cell samples and `Level3-RNA` labels, formed leave-one-donor-out folds sampling 1,667, 1,667, and 1,666 RNA cells from the other three donors (15,737 query cells; 132 non-control antibodies, 123 shared slots). References overlapped across folds but never with the fold query. A secondary run fixed 2,500 RNA cells each from the first two donors to test the other two.

#### Matched-edge controls

Reciprocal Hao runs compared equal weights on all candidate edges, equal weights on *A*^+^, and continuous weights (1). Two sequential preregistered core-model rounds on Stephenson sealed predictions before unblinding and verified identical positive edge sets, batch indices, masks, and update counts per donor and seed. Ranking controls sorted original positive scores onto edges ordered by ascending diagonal-CCA projection similarity or by either directional term of (1), preserving the exact weight multiset (fixed label-free random tie-breaking). A weighted anchor graph sets both each cell’s total weight and its allocation across neighbors; we compare assignments preserving distinct properties on identical graphs, batches, masks, and settings. Endpoint-total controls let *r*_*i*_ = ∑_*j*_ *w*_*ij*_ and *c*_*j*_ = ∑_*i*_ *w*_*ij*_ on *A*^+^; single-endpoint controls split each total equally across incident edges, and the dual-endpoint control solved the maximum-entropy (ME) program

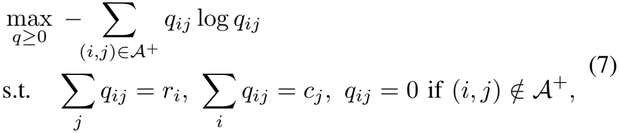

via iterative proportional scaling from all ones. The ME solution is unique; margin-preserving shuffles instead initialized scaling from randomly permuted positive scores. On *A*^+^, the ME solution has multiplicative form *q*_*ij*_ = *a*_*i*_*b*_*j*_, with endpoint factors set by *r*_*i*_ and *c*_*j*_. Totals acted on the full graph; training still normalized per batch via (3).

#### Cell-level changes and F1 decomposition

Across rare-class query cells, paired seed predictions between core scVouch and equal weights counted wrong-to-right flips as corrections and right-to-wrong flips as new errors (net accuracy gain = difference over paired calls). Among nonisolated cells, high and low groups were defined by whether mean incident weight exceeded the donor-wide retained-edge mean. Gains were contrasted within donor–type pairs containing both groups, then averaged over types within donors and across donors. Per-type Rare-F1 shifts decomposed exactly into signed true-positive (TP) and false-positive (FP) terms by averaging both replacement orders (Supplementary Note S3).

#### D. Unified Readout, Statistical Inference, and Separability

Cross-donor comparisons used a unified **cosine distance-weighted 15-NN readout** (native Seurat/scJoint outputs in Supplementary Table S3). Hao evaluated 10 configurations across MaxFuse, Seurat, GLUE, and scJoint [4]–[6], [13]; adapted BiCLUM and MMIHCL ran on the reciprocal pair [16], [17] (Supplementary Note S4). Rare-F1 averages class F1 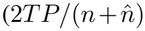, keeping zero hits as 0) over present query types with reference frequency in (0, 2%); differences are reported in percentage points (pp). Macro-F1 covers all present types; accuracy is cell-weighted. Seeds (42–46) are averaged per donor before equal donor weighting. The retrospective external comparator selects the top external configuration per donor and metric; fixed-configuration means appear alongside it.

Hao Rare-F1 differences used one-sided exact Wilcoxon signed-rank tests; 95% CIs used 100,000 donor bootstrap resamples (site-stratified in Stephenson). Within-donor label-free fits evaluated hidden pairings via bidirectional cosine FOSCTTM (lower = better) and disjoint 50/50 RNA/ADT splits, replacing label prototypes in scVouch-ST with anchor-matched clusters (Supplementary Note S1). Preregistered ranking criteria required original-minus-projection stratified 95% CI *>* 0 and positive means in both sites; the node-total round jointly required CIs excluding 0, concordant site signs, and three-way Holm-adjusted two-sided exact sign-test *P <* 0.05 across high-minus-low gain, ME-minus-equal, and original-minus-ME Rare-F1 (Supplementary Note S3).

For cross-study diagnostics, a separate cosine 15-NN graph (*N*_*k*_(*i*), no self-loops) was built on column-standardized CLR counts of all non-control antibodies per donor. For type *c* with *n*_*c*_ ≥ 2 among *N* query cells, same-type enrichment above random mixing is

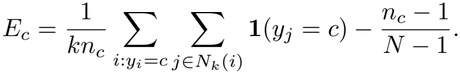

Within each donor, average ranks of *E*_*c*_ and scVouch-ST per-type F1 were residualized against ranks of reference and query counts (with intercept); residual Pearson correlation yielded partial Spearman *ρ* (≥8 complete types, 10,000 bootstrap resamples, site-stratified in blood). Because *E*_*c*_ uses true labels, it is strictly post-evaluation. Anchor destination share from reference type *c* to query type *d* equals positive edge weight from *c* to *d* divided by total outgoing positive weight from *c* (averaged over donors where *c* exists in both modalities with nonzero weight). Marrow locked both *E*_*c*_ and pooled plasma-lineage (PC-1 + PC-2) destination tests pre-fitting while retaining subtype resolution for F1 (Supplementary Note S2).

## III. Results

### A. Hao Held-Out Benchmark: Rare- and Fine-Level Gains

Resolving broad lineages versus rare subtypes places distinct demands on alignment. On the six held-out Hao donors, MaxFuse pivot led Macro-F1 at coarse Level-1 (0.8543 vs. 0.8315 for scVouch-ST), whereas scVouch-ST led at fine Level-3 (0.3023 vs. 0.2681; Supplementary Table S3). The primary prespecified evaluation targeted Level-2 across 19 reference rare types (*<* 2%).

scVouch-ST outperformed the retrospective donor-best external comparator in all six held-out donors (Fig. 2a, Table I). Mean Rare-F1 rose from 0.3371 to 0.3962 (+5.91 pp, 95% donor bootstrap CI 3.57–8.13, one-sided exact Wilcoxon *P* = 0.015625; minimum +1.08 pp in donor P8). Macro-F1 rose by 5.18 pp (CI 4.13–6.08; Fig. 2b). Both point estimates exceeded 5 pp, though both CIs spanned that threshold. Core scVouch beat the comparator in 6/6 donors (+4.95 pp Rare-F1).

**Fig. 2.**
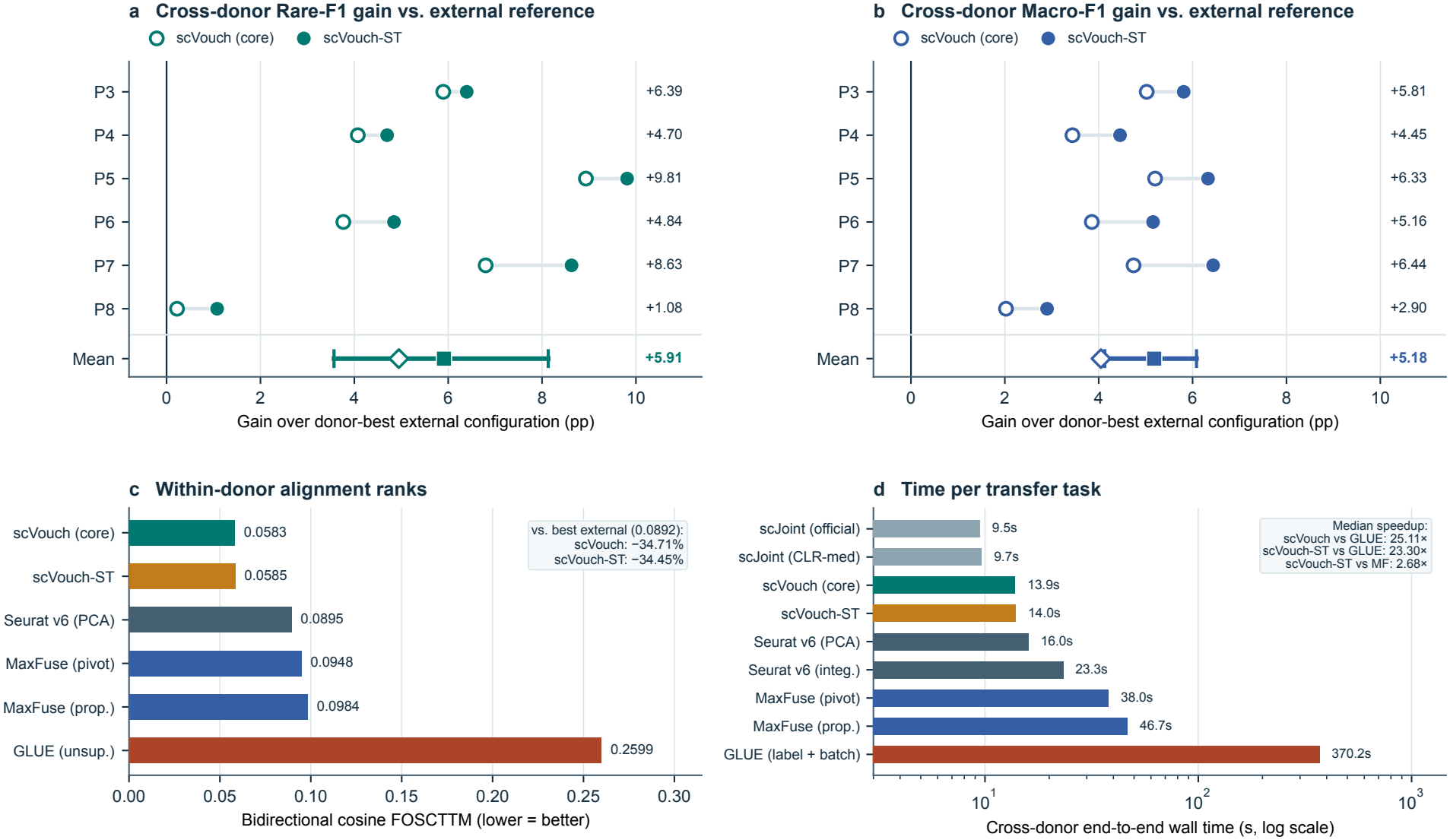
Transfer gains across six held-out Hao donors. (a,b) Differences from the best external configuration selected per donor and metric (numbers show scVouch-ST gains in pp; bars show 95% donor bootstrap CIs). (c) Independent within-donor alignment with cell identities hidden. (d) End-to-end runtime per cross-donor run.

**TABLE I.** Cross-Donor RNA-to-ADT Transfer in Two Blood Studies (Donor Means; Additional Results in Supplementary Tables S1, S4, S6, and S11)

| Study | Model / comparator | Rare-F1 | Macro-F1 | Acc. |
|---|---|---|---|---|
| Hao (*n* = 6) | MaxFuse pivot | 0.3311 | 0.4476 | 0.8148 |
|  | MaxFuse prop. | 0.3360 | 0.4502 | 0.8130 |
|  | Retrospec. comp. | 0.3371 | 0.4509 | 0.8162 |
|  | scVouch | 0.3866 | 0.4914 | 0.8193 |
|  | scVouch-ST | 0.3962 | 0.5028 | 0.8343 |
| Stephenson (*n* = 17) | MaxFuse pivot | 0.1058 | 0.2094 | 0.4746 |
|  | MaxFuse prop. | 0.1046 | 0.2089 | 0.4744 |
|  | Retrospec. comp. | 0.1072 | 0.2106 | 0.4760 |
|  | scVouch (uniform) | 0.1363 | 0.2203 | 0.4527 |
|  | scVouch (ME) | 0.1509 | 0.2378 | 0.4783 |
|  | scVouch | 0.1531 | 0.2396 | 0.4780 |
|  | scVouch-ST | 0.1540 | 0.2432 | 0.4871 |

Cell-type transfer and exact cell pairing are distinct. In separate label-free within-donor paired fits, scVouch-ST reached mean bidirectional cosine FOSCTTM 0.0585, 34.45% below the donor-best external mean (0.0892; Fig. 2c), yet exact top-1 matching was 0.84%. On disjoint 50/50 RNA/ADT donor splits, core scVouch averaged 0.3668 Rare-F1, beating the comparator in 5/6 donors (*P* = 0.078125; Supplementary Table S2 and Note S4). End-to-end single-GPU runtime for scVouch-ST averaged 13.99 s per cross-donor fit—median speedups of 23.30× over the fastest GLUE and 2.68× over the fastest MaxFuse configuration, while scJoint was faster (Fig. 2d; Supplementary Tables S1, S4).

### B. Independent Multicenter Validation and Subtype Heterogeneity

Because every donor-best external F1 in Hao came from MaxFuse, we evaluated both MaxFuse variants alongside scVouch and scVouch-ST on the independent Stephenson healthy blood cohort (different antibody panel and taxonomy; Table I, Fig. 3). Two Newcastle donors provided RNA; 8 Newcastle and 9 Cambridge donors provided 58,698 query ADT cells.

**Fig. 3.**
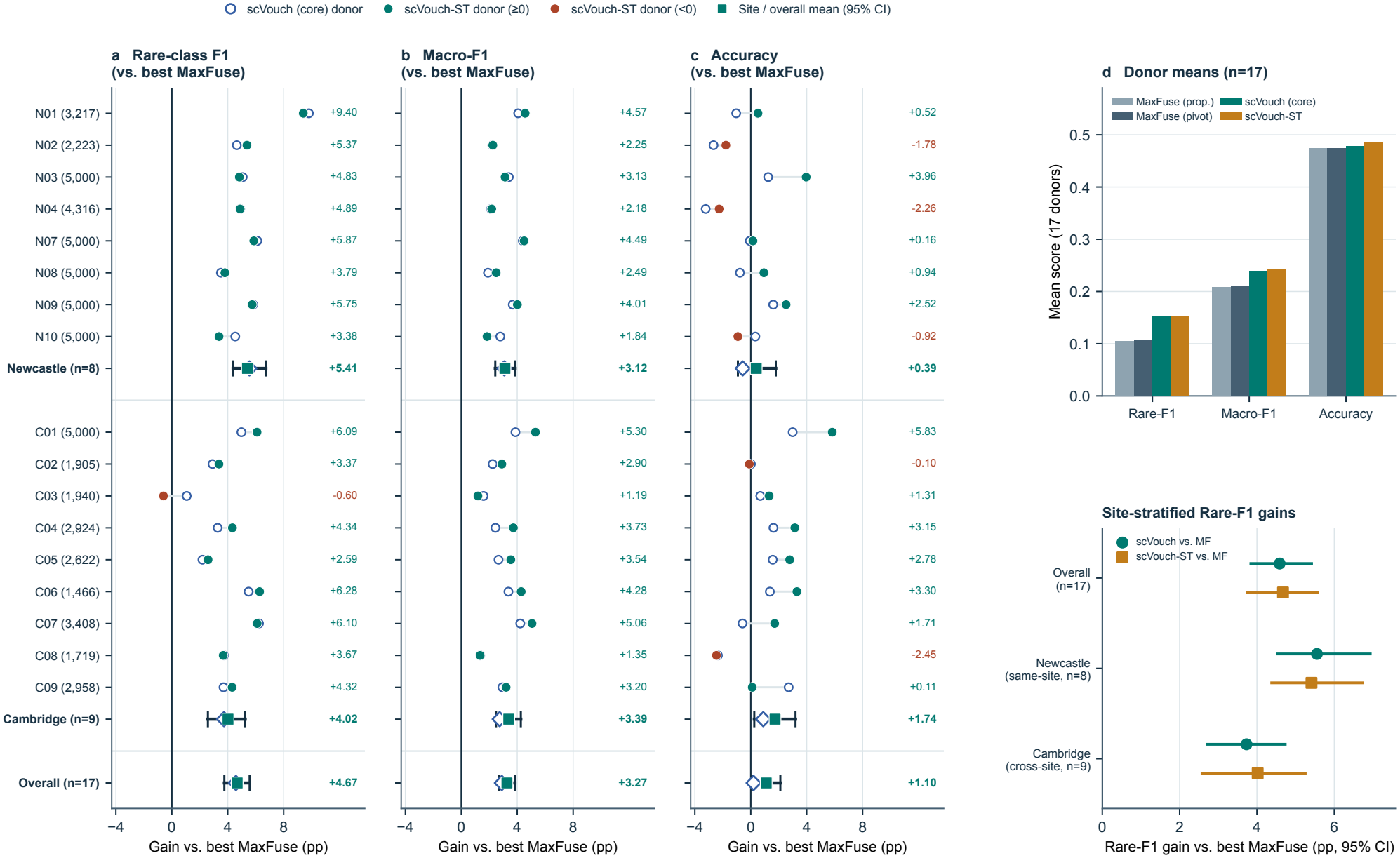
Rare-class gains across both sites in Stephenson blood (*n* = 17). (a–c) Donor differences from the better of two MaxFuse projections per metric (parentheses: query cells). (d) Mean scores and differences by site sharing a Newcastle reference.

In the prespecified test, scVouch-ST beat the better MaxFuse projection in 16/17 donors (+4.67 pp Rare-F1, site-stratified 95% CI 3.76–5.57; exception C03, −0.60 pp; Supplementary Table S6). Core scVouch beat both MaxFuse configurations in 17/17 donors (+4.59 pp, CI 3.84–5.41; Newcastle +5.55 pp, Cambridge +3.73 pp; Fig. 3d). Overall accuracy differed from MaxFuse by only +0.20 pp (CI −0.58 to +0.94), confirming that abundant lineages mask rare-class shifts. Self-training added just +0.09 pp Rare-F1 over core scVouch (CI −0.26 to +0.38), while lifting Macro-F1 (+0.37 pp) and accuracy (+0.90 pp; Table I and Supplementary Table S10).

Aggregate gains did not hold uniformly across subtypes (Supplementary Fig. S1). Plasmablasts showed the largest scVouch-ST gain in Hao (39 cells, 5 donors, +27.33 pp F1), yet Stephenson had only 4 reference plasmablasts and yielded zero hits across 34 query cells in 13 donors for both methods; 13 of 28 rare types had zero hits under both scVouch-ST and MaxFuse. On the descriptive Hao reciprocal pair (P1 ↔ P2), core scVouch, adapted BiCLUM, and MMIHCL averaged 0.3274, 0.2750, and 0.2335 Rare-F1 (Supplementary Table S5), yet BiCLUM beat core scVouch on plasmablasts in both directions (0.951 vs. 0.075; 0.361 vs. 0.129; unified 15-NN readout). The cross-method advantage combines several algorithmic differences, and self-training added minimally to Stephenson Rare-F1; we therefore isolate anchor weighting in core scVouch under matched graphs, sampling trajectories, and optimization settings.

#### C. Fixed-Edge Controls: Ranking and Endpoint Totals

In reciprocal Hao transfers, pruning zero-overlap edges lowered direct anchor coverage of rare query cells (from 99.07% and 99.38% to 95.21% and 92.08%) while raising equal-weight Rare-F1 from 0.2823 to 0.2967. Continuous overlap weights on those identical edges lifted Rare-F1 to 0.3274 (+3.06 pp) and raised rare-reference anchor weight reaching same-type query cells from 42.83% and 36.54% to 58.06% and 66.57% (Supplementary Fig. S2; Supplementary Tables S7, S10). In Stephenson, 527,281 of 754,345 candidates passed pruning. Table I reveals a three-step ladder: uniform weights on retained edges already beat MaxFuse by +2.91 pp Rare-F1 (0.1363 vs. 0.1072) but at lower overall accuracy (0.4527 vs. 0.4760); continuous weights on those identical edges and batches raised Rare-F1 to 0.1531 (+1.68 pp, CI 1.27–2.08, 16/17 positive) while restoring accuracy (0.4780); and ME reallocation preserved most of both gains (0.1509 Rare-F1, 0.4783 accuracy).

Reassigning the exact weight multiset on retained edges separated ranking from weight values (Fig. 4, Supplementary Table S11). Diagonal-CCA projection ranking yielded 0.1405 Rare-F1, trailing neighborhood ranking by 1.26 pp (CI 0.88 – 1.65, 15/17 positive; Newcastle +1.64 pp, Cambridge +0.92 pp; C03 −0.40 pp, C05 −0.13 pp). Dropping the focal trio (DC1, switched memory B, DC3) reduced the gap to 0.35 pp (CI 0.09–0.63). Against RNA-to-ADT and ADT-to-RNA rankings, bidirectional ranking differed by −0.09 and +0.05 pp (both CIs spanned 0; Holm *P* = 1.000), leaving bidirectional averaging unestablished.

**Fig. 4.**
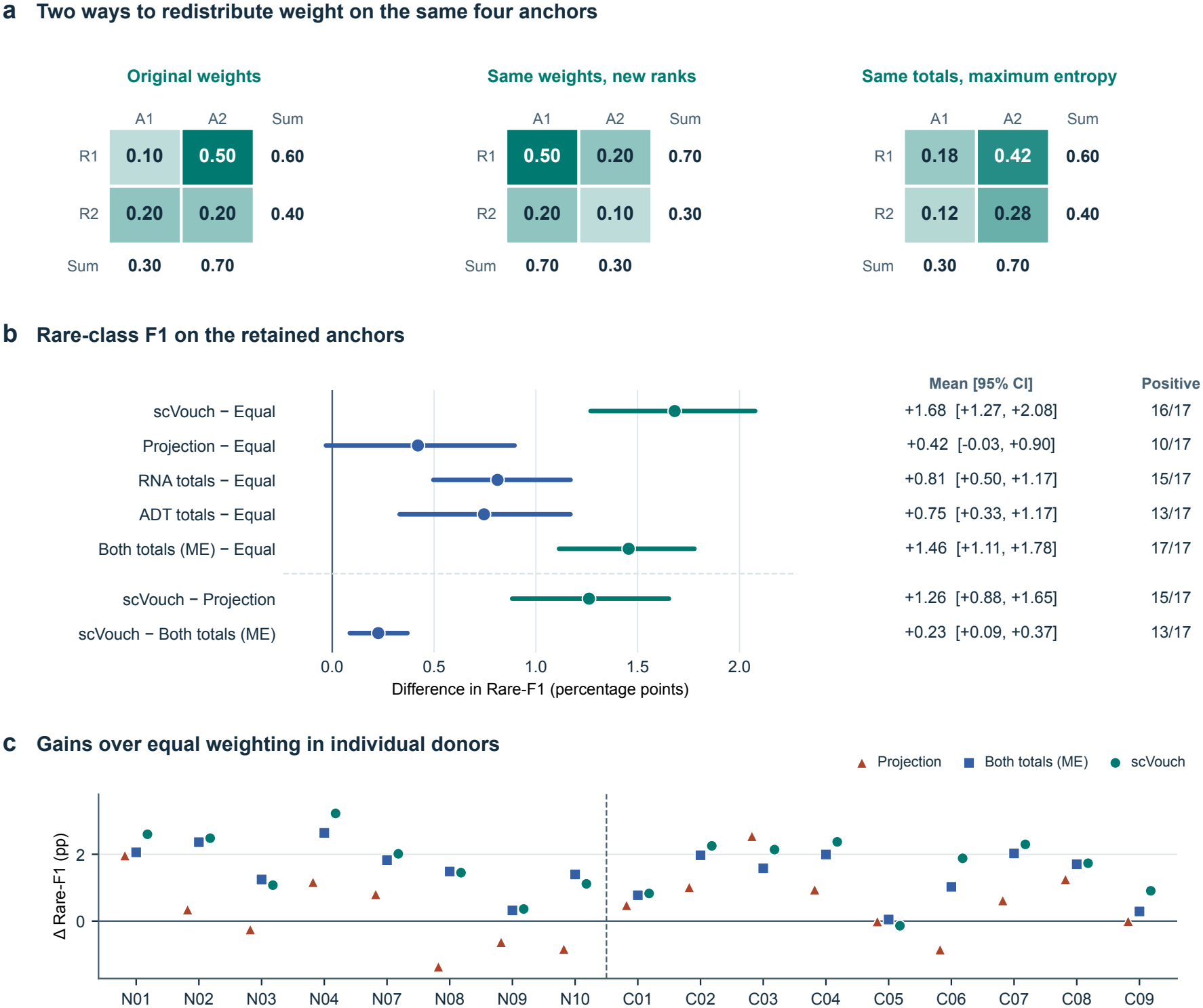
Separating anchor ranking from endpoint cell-total weights. (a) Illustrative two-by-two graph: reordering preserves weights; maximum entropy (ME) preserves both endpoint totals. (b) Paired Rare-F1 differences in Stephenson (donor means and site-stratified 95% bootstrap CIs). (c) Donor-level differences versus uniform weighting on identical retained edges.

Preserving only RNA or only ADT cell totals raised Rare-F1 over uniform weights by 0.81 pp (15/17 positive) and 0.75 pp (13/17 positive). Preserving both via ME allocation altered 92.8%–96.2% of edge weights per donor by *>* 1% yet beat equal weighting in 17/17 donors (+1.46 pp, CI 1.11– 1.78, Holm *P* = 0.000046), reproducing ≈87% of the original mean gain (dropping the focal trio: +0.40 pp, CI 0.10–0.74, near zero in Newcastle). Original scores beat ME in 13/17 donors (+0.23 pp, CI 0.09–0.37), but exact sign-test Holm *P* = 0.098 missed the joint criterion. Against margin-preserving shuffles, original scores gained +0.24 pp over a fixed per-donor shuffle (Holm *P* = 0.147) and +0.47 pp over per-seed shuffles (Supplementary Table S11). Thus preserving neighborhood-derived endpoint totals reproduced most of the average weighting gain (dropping to +0.40 pp outside the focal trio), while the residual gain of original pairwise scores (+0.23 pp, Holm *P* = 0.098) established neither superiority nor equivalence.

#### D. Rare-Cell Recovery and False-Positive Suppression

Across 186 donor–type pairs (17 donors, 24 types) containing both high- and low-mean-weight ADT cells, equal-weight accuracy was already 34.55% (high) versus 15.55% (low). Weighting raised accuracy by +2.77 and +0.74 pp; the paired difference (+2.03 pp, CI −0.57 to +4.82, Holm *P* = 0.332) was not significant, indicating that mean incident weight tracked baseline accuracy but did not establish differential benefit from weighting.

The same aggregate F1 gain arose from distinct annotation outcomes. Exact decomposition of Stephenson’s 1.68 pp weighting gain assigned +1.03 pp to recovered TPs and +0.65 pp to reduced FPs (Fig. 5a–b, Supplementary Table S12). Recall rescue dominated DC1, nearly doubling recall from 26.96% to 51.74% (50 corrections versus 0 new errors on the DC1-to-`CD83_CD14_mono` route; +0.69 pp total: +0.52 TP, +0.18 FP); FP suppression dominated `HSC_erythroid`, where recall stayed near 50% (50.00% to 49.23%) while net false calls fell by 173 (327 removed, 154 added; +0.20 pp); and boundary trade-offs harmed unswitched memory B cells (−0.09 pp; 1 correction vs. 21 new naive B miscalls). Crucially, higher mean Rare-F1 coexisted with more completely missed rare types: 17 of 28 rare types had zero hits across all donors and seeds under core scVouch, versus 14 of 28 under uniform weighting. Across 7,035 true rare-class query cells over five paired seeds, 669 gained hits, 449 lost hits, and 5,917 tied; of those tied, 4,271 were never hit in either arm (including all 1,109 cells in the 12 types with 1–5 RNA reference cells). Stratified on the fixed training ADT 15-NN graph, cells with 0 same-type neighbors lost 0.40 pp net accuracy under weighting, whereas 1–7 and 8–15 neighbors gained 1.22 and 2.87 pp (Fig. 5c, Supplementary Table S13; exploratory matched contrasts appear therein).

**Fig. 5.**
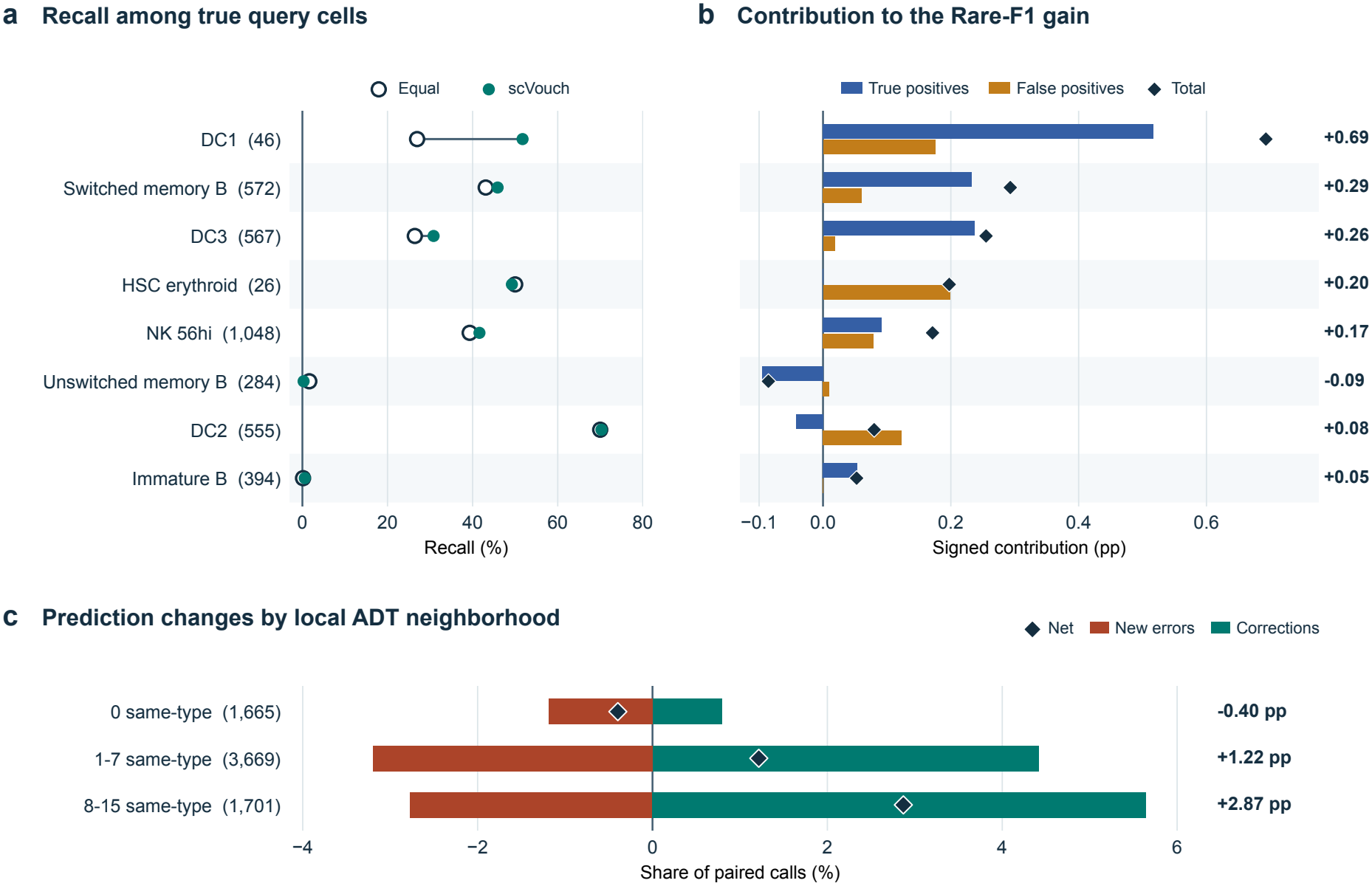
TP rescue and FP reduction contribute differently to Rare-F1. (a) Recall across five paired seeds. (b) Signed TP and FP contributions to donor-averaged Rare-F1 (eight largest absolute contributions). (c) Corrections and new errors stratified by same-type neighbors in the fixed ADT graph (diamond: net difference).

#### E. Cross-Tissue Boundaries: Separability Replicates, Anchor Skew Does Not

Reference count alone did not govern transfer. Holding core scVouch embeddings fixed and expanding voting references from 1 to 7 cells (15 types) raised mean F1 by 5.31 pp, yet at least half of types had zero mean change; omitting the top three cut the gain to 0.64 pp (at 7 reference cells each, DC1 rose from 0 to 0.536 while IgA plasma stayed at 0; Supplementary Notes S2, S4).

We next asked whether protein-neighborhood separability *E*_*c*_ characterizes general subtype recoverability or specifically identifies subtypes that benefit from weighting. Across 317 eligible Stephenson donor–type pairs (55 singletons excluded) controlling for reference and query counts, within-donor partial Spearman *ρ*(*E*_*c*_, F1) was positive in 17/17 donors for scVouch-ST (mean 0.523, CI 0.442–0.599), with similar values for core scVouch (0.497), equal weights (0.474), MaxFuse pivot/propagated (both 0.451), and excluding DC1 and IgA plasma (0.498). By contrast, *E*_*c*_ correlated weakly with weighting gain (core minus equal: *ρ* = 0.139, CI 0.040–0.234), and mean candidate-score correlation with F1 fell from 0.264 to 0.051 (CI −0.029 to +0.135) after adjusting for *E*_*c*_. Because *E*_*c*_ uses true query labels, it is a post-evaluation diagnostic; similar correlations across evaluated models indicate a shared separability effect rather than universal method independence (Fig. 6a–c, Supplementary Table S8).

**Fig. 6.**
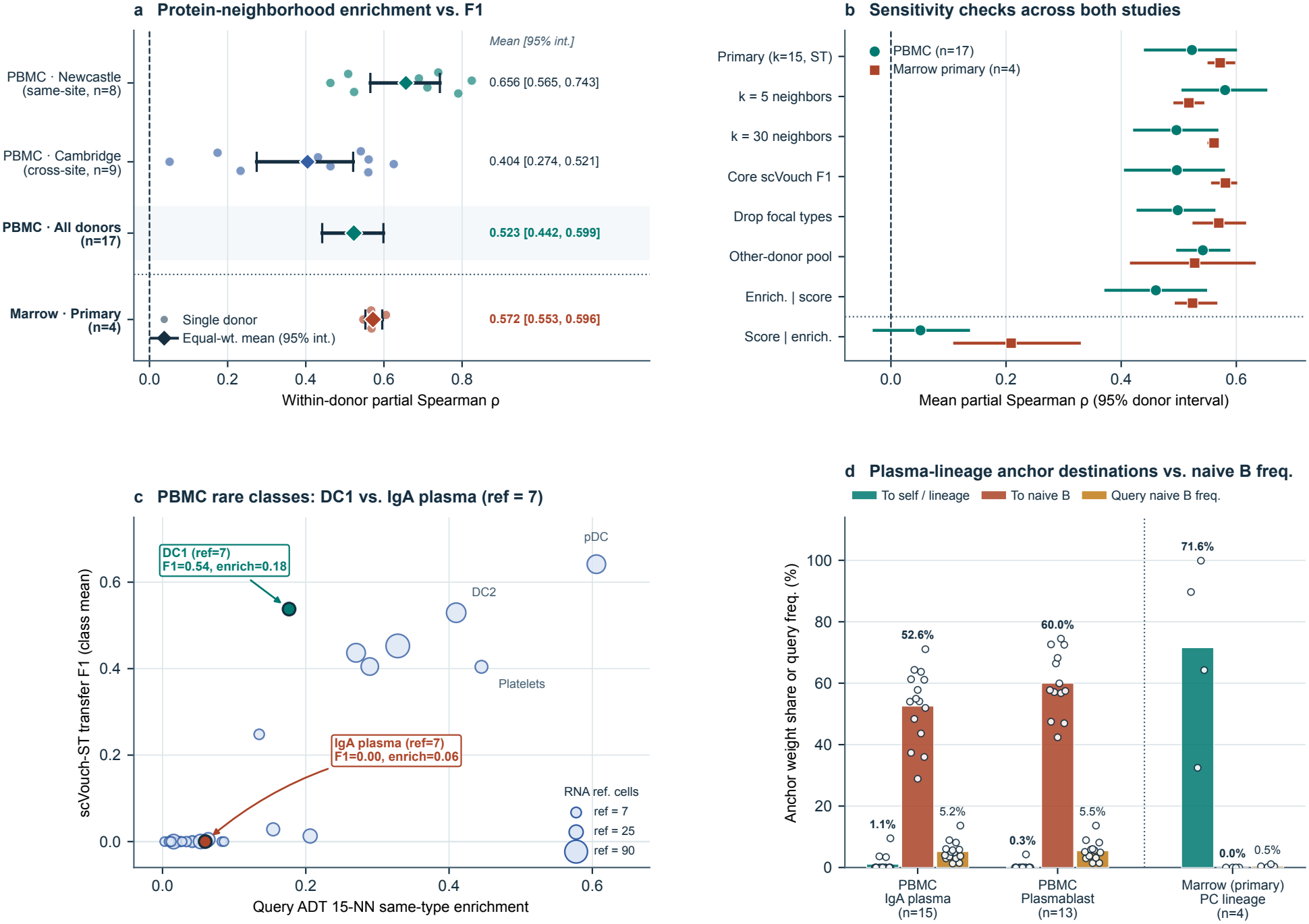
Protein-neighborhood enrichment tracks F1 across blood and marrow. (a) Partial rank correlations controlling for reference and query counts. (b) Sensitivity checks (last two rows mutually adjusted; Supplementary Table S8). (c) Class means for 27 blood types (highlighted: 7 reference cells). (d) Positive anchor-weight destination shares vs. naive B frequency (marrow plasma pooled for lineage only; points: donors; bars: 95% CIs).

In the prespecified bone marrow replication (236 pairs, 65 rare types, 10 singletons excluded), donor correlations were 0.568, 0.547, 0.605, and 0.567 (mean 0.572, CI 0.553–0.596), holding after omitting both plasma types and cDC1 (0.570) and using other donors as neighbor pools (0.528; Fig. 6a–b). Overlapping fold references limit CI interpretation to these four donors; marrow did not test equal versus continuous weighting.

Conversely, blood plasma-cell anchor destinations did not replicate in marrow (Fig. 6d). Post hoc tracking in blood sent 52.57% (IgA plasma) and 60.01% (plasmablasts) of positive anchor weight to naive B cells (query frequencies 5.21% and 5.45%), versus only 1.10% and 0.33% to the same type. In the prespecified pooled marrow plasma-lineage test, naive B cells appeared in all four donors yet received 0% of positive plasma-cell edges (0.48% background; 2 of 1,256 candidates, both scored 0), while 71.57% (range 32.46%–99.88%) stayed within plasma cells (Supplementary Table S9). High within-lineage connectivity still yielded unequal subtype F1 (PC-1 0.570 vs. PC-2 0.157). Destination shares reflect outgoing anchor weight, not misclassification rates.

## IV. Discussion

Across two blood cohorts, scVouch improved rare-cell RNA-to-ADT transfer while defining concrete reliability boundaries for biomedical immune profiling. Fixed-edge audits decomposed gains that standard benchmarks conflate: endpoint weight totals reproduced most of the mean weighting gain, comprising both recovered true positives and suppressed false calls. Blood cohorts showed cohort-dependent self-training value (+0.96 pp Hao vs. +0.09 pp Stephenson), while marrow separated reproducible protein-neighborhood separability from blood-specific plasma-cell anchor destinations.

### Endpoint weight allocation versus pairwise scoring

Comparing weighted with uniform anchors alone cannot separate endpoint weight totals from pairwise allocation. Here, ME reallocation altered 92.8%–96.2% of weights per donor by *>* 1% yet beat uniform weights in 17/17 donors (≈87% of mean gain). Anchor-weighting benchmarks should thus include margin-preserving controls. Still, ME relies on original scores to set totals, sparse topology fixes some weights (e.g., degree-one cells), the ratio is not causal mediation, and original minus ME (+0.23 pp, Holm *P* = 0.098) established neither superiority nor equivalence; bidirectional averaging likewise remains unresolved.

### Failure-mode auditing for rare subsets

In computational immunophenotyping, missed cells and false calls carry asymmetric costs. Aggregate Rare-F1 gains can mask target recovery, false-call suppression, or concentration in a few phenotypes alongside persistent zero-hit classes (17/28 core vs. 14/28 uniform). In Stephenson, mean candidate scores showed little residual association with scVouch-ST F1 after adjustment for *E*_*c*_ (partial *ρ* = 0.051; IgA plasma: 0.0404 score, 1.10% same-type weight vs. DC1: 0.0114, 59.65%). Rare-cell benchmarks should pair F1 with recall, false-positive routes, zero-hit counts, and reference coverage.

### Cross-tissue transferability and limitations

Enrichment *E*_*c*_ tracked F1 across blood and marrow, diagnosing panel-to-taxonomy alignment post hoc (not on unlabeled queries). Plasma-cell skew toward naive B cells did not replicate in marrow, where frequency, panel, reference mix, and granularity shifted jointly. MaxFuse led Hao Level-1 Macro-F1, BiCLUM beat core scVouch on plasmablasts in both reciprocal Hao transfers, and self-training added little in Stephenson. All fits are transductive on full query batches; BiCLUM/MMIHCL used two development donors; both control rounds reused 17 Stephenson donors; marrow folds shared references; and two low-ADT Stephenson donors were excluded before training. Prospective cohorts should test whether local protein density predicts weighting gains under fixed granularity.

## V. Conclusion

scVouch improved rare immune-cell annotation in two blood cohorts via topology-weighted contrastive learning on fixed within-modality graphs. Matched-edge audits showed endpoint weight totals reproduced most of the average weighting gain, with subtype shifts combining true-positive recovery, false-positive reduction, and persistent zero-hit gaps. Protein-neighborhood separability tracked F1 across blood and marrow, whereas plasma-cell anchor skew did not replicate, motivating endpoint-preserving controls and subtype-resolved audits for cross-modal immune profiling.

## Data and Code Availability

Public matrices are available under `GSE164378` (Hao), `E-MTAB-10026` (Stephenson), and `GSE245108` (Zhang). Standalone package `scvouch` (v1.0.0) and a separate reproducibility repository (bridges, adapters, frozen outputs, protocols, audit scripts) will receive public URLs and archival DOIs upon publication; raw matrices are not redistributed.

## Author Contributions

X.C. conceived the study and designed the method. W.G. implemented the method, conducted the experiments, and analyzed the results. X.C. and W.G. wrote the manuscript. Z.X. assisted with the experiments and analysis. M.L. supervised the study. All authors reviewed the manuscript.

