## Supplementary Materials for "scVouch: Topology-Weighted Contrastive Learning for Auditable Rare Immune-Cell Transfer"


#### Supplementary Note S1 Donor isolation and prespecified comparisons

- **Hao PBMC Day 0 cohort (GEO `GSE164378`, annotated count matrices distributed by UniVI via Zenodo `10.5281/zenodo.22883697`):** Reference donors (P1 and P2, 5,000 cells each) and held-out query donors (P3–P8, 29,698 cells total) were subsampled without stratification using a deterministic hash of donor and cell barcode and physically separated. Method adapters received anonymized, independently permuted count matrices and the audited 204/228 antibody-to-gene bridge, with reference labels supplied where required. Held-out query annotations were withheld during fitting. All 900 runs (420 cross-donor, 240 intra-donor paired, 240 intra-donor disjoint) completed on a single NVIDIA RTX 3090, and all model predictions were finalized prior to held-out evaluation.

- **Hao reciprocal two-donor benchmark:** Donors P1 and P2 alternated as source RNA reference and query ADT (5,000 cells each, 5 seeds). Both adapted BiCLUM and MMIHCL ran on anonymized matrices and bridge indices (input-size validation details in Supplementary Note S4). Readout predictions were independently replayed in double-precision NumPy across 200,000 classifications with zero disagreements.

- **Stephenson healthy PBMC multi-center cohort (`E-MTAB-10026`):** Two Newcastle reference donors (2,500 RNA cells each) and 19 candidate query donors (up to 5,000 ADT cells each) were drawn from `layers/raw`. Pre-training QC ($\geq 1{,}000$ nonzero ADT cells) excluded N05 (299/1,190) and N06 (520/2,096), leaving 17 query donors (8 Newcastle, 34,756 cells; 9 Cambridge, 23,942 cells). Five configurations $\times$ 5 seeds yielded 425 fits. Model predictions were finalized prior to evaluation against query annotations, and all 1,275 metric summaries and 85 paired sampling trajectories across 1,467,450 classifications were independently verified.

**Primary endpoint and four prespecified criteria.** The Hao held-out study prespecified scVouch-ST. Five seeds were averaged per configuration before selecting the highest-scoring external comparator separately for each donor and metric; fixed-configuration means are reported in Supplementary Table S1, with donor-specific comparisons in Supplementary Table S4. Mean gains in Rare-F1 and Macro-F1 each had to reach at least 5 pp, with Rare-F1 additionally passing a one-sided exact Wilcoxon signed-rank test ($P < 0.05$). Relative worsening in intra-donor paired FOSCTTM could not exceed 5%, and median speedup over the fastest GLUE configuration per donor had to reach at least $3\times$. Observed values were $+5.91$ pp ($P = 0.015625$), $+5.18$ pp, $-34.45\%$ (95% CI $[-38.53\%, -31.61\%]$), and $23.30\times$ (CI $[22.87, 27.72]\times$). Speedup over MaxFuse is reported as a supplementary comparison. Both F1 intervals crossed the 5 pp threshold.

**Supervision in intra-donor alignment.** Paired tasks hid true cell correspondences; disjoint tasks split each donor into non-overlapping halves per seed. Both were fitted independently. For scVouch-ST, MiniBatchKMeans formed 32 clusters per modality and matched clusters using anchor weights without cell labels. Disjoint transfer used RNA labels only during post-training voting. Exact top-1 paired hit rate was only 0.843% (scVouch-ST) and 0.853% (core scVouch), so lower FOSCTTM reflects improved average relative ranking rather than exact matching.

**Development–evaluation separation.** Hao donors P1 and P2 served as development donors. The primary configuration and evaluation criteria were fixed before held-out evaluation. Results from development and earlier pilot experiments were excluded from all reported held-out and independent-cohort estimates.

### Supplementary Note S2 From blood observations to independent marrow replication

**Pruning versus weighting.** In reciprocal Hao runs, we compared uniform weights on all candidate edges, uniform weights on positive-score edges, and continuous overlap weights on the same positive-score edges. The latter two shared endpoints, batch order, and sampling trajectories. Degree-stratified score shuffling broke edge-to-score assignment while preserving approximate degree structure. In Supplementary Table S7, coverage is the fraction of cells with at least one retained edge, and same-type share (purity) is the fraction of total weight on same-type edges. The 85 paired Stephenson trajectories were verified separately. Supplementary Table S10 separates isolated weighting contrasts from multi-component changes.

**Varying the voting reference count.** In Stephenson, seed-42 core scVouch embeddings were frozen and verified against archived predictions. Fifteen rare types with at least 7 reference cells were tested one at a time, retaining all labels for other types. Across donors, 20 nested reference subsets kept 1, 4, or 7 cells of the focal type ($232 \times 20 \times 3 = 13{,}920$ records). Averaging over subsets, eligible types, and donors gave mean F1 scores of 0.0549, 0.0928, and 0.1080, compared with 0.2327 using full references. Increasing from 1 to 7 cells gained 5.31 pp (95% CI 4.25–6.37). This intervention alters only voting competition without retraining embeddings.

**Marrow cohort and evaluation protocol.** After blood cohort results and marrow class counts were inspected, the analysis protocol and antibody-to-gene bridge were locked prior to fitting. Unenriched samples of nucleated cells BF21, BM27, WF26, and WM34 are denoted B1–B4. Thirty-six of 16,098 target labels lacked matching barcodes. Of 16,062 matched cells, B2 was capped at 5,000 (excluding 325 cells from that query fold). Query counts were 4,318, 5,000, 2,463, and 3,956. Model outputs across all 60 fits and six anchor graphs were finalized and integrity-checked prior to scoring. Because donors serve as references in other folds, this constitutes a prespecified leave-one-donor-out replication rather than a fully blinded cohort.

**Replication criterion for enrichment.** Each fold required at least 8 complete rare types for partial Spearman correlation. Directional consistency required all four folds to be evaluable, all four correlations positive, and both mean and 95% CI lower bound above zero. Positive mean with mixed signs was classified as partial consistency; non-positive mean as unsupported; missing folds as insufficient. Even under independence, four positive signs carry a minimum one-sided sign-test $P$ of 1/16. In the fixed-reference check using B1 and B2 as references, partial correlations for B3 and B4 were 0.625 and 0.576 (reusing original queries without adding biological samples). Using other donors as the neighbor pool allowed query singletons. Mean candidate edge score included zero-score edges.

**Replication criterion for plasma-cell destinations.** PC-1 and PC-2 edges were pooled to compute shares directed to naive B cells and to the plasma lineage itself, requiring at least three evaluable donors. Directional replication required mean naive B share to exceed both query naive B frequency and self-lineage share, with each difference strictly positive in a majority of donors. Exceeding background alone was labeled enrichment. Neither condition held in any of the four folds. Because pooling operates at the lineage level, it does not separately resolve IgA plasma cells and plasmablasts.

### Supplementary Note S3 From anchor ranking to endpoint weight totals

**Sequential design of matched-edge controls.** Both matched-edge control rounds reused the Stephenson healthy blood split. Round 1 fixed the ranking controls prior to training, confirmed exact reproducibility of core scVouch (seed 42 across all 17 donors) on predictions, retained edges, and training trajectories, and executed four new arms of 85 fits each. Round 2 fixed the node-total and cell-level analyses after Round 1 outcomes were observed and executed four additional arms of 85 fits each. In each round, predictions were finalized prior to evaluation against query annotations. Previously finalized core and uniform-weight fits served as shared comparators and were not double-counted.

**Ranking and ties.** Neighborhood overlaps were computed on the full candidate graph and ranked over edges with positive bidirectional mean. Because either directional intersection is non-empty if and only if at least one candidate edge links the two neighborhoods, neither directional score contained zeros on the retained set. The two directions had 523,803 and 523,812 edges tied with at least one other edge. A single label-free random priority broke ties within each donor. Median within-donor Spearman correlations with original weights were 0.980 and 0.944 for directional rankings, versus 0.481 for projection-similarity ranking. Round 1 designated original versus projection ranking as primary; the remaining three contrasts (two directional rankings and one fixed shuffle) formed one Holm family.

**Maximum entropy versus margin-preserving shuffles.** Given positive support and endpoint totals, strict concavity makes the solution to main-text Equation (7) unique. ME scaling starts from all ones on $\mathcal{A}^+$; margin-preserving shuffles start from a random permutation of original positive scores. Round 1 shuffled once per donor; Round 2 shuffled independently per seed (paired one-to-one with training seeds, so shuffle and seed variance are not separately identified). Both iterative scalers satisfied maximum relative row/column error $\leq 10^{-6}$ in double precision ($\leq 2 \times 10^{-6}$ in float32), keeping non-retained entries at zero. Any control changing fewer than 25% of edges by $> 1\%$ or yielding normalized $L_1 < 0.05$ was excluded from edge-specific interpretation. Observed normalized $L_1$ distances were 0.171–0.232 for ME and 0.551–0.667 across the 85 Round 2 shuffles.

**Statistical units in Round 2.** Three prespecified tests were Holm-adjusted together. The high-versus-low mean-weight comparison required $\geq 12$ donors and $\geq 5$ per center with matched types; 17 donors, 24 types, and 186 donor–type pairs qualified (2,833 high-weight and 2,657 low-weight cells). For each pair, equal-to-weighted accuracy changes were subtracted and averaged by type then donor. Rare-F1 contrasts retained all evaluable types. Two-sided exact sign tests dropped differences with absolute value $\leq 10^{-12}$ pp. Because CIs assess means while sign tests assess direction, joint interpretation required CI excluding zero, same sign in both centers, and Holm $P < 0.05$. Both rounds drew 100,000 site-stratified donor bootstrap resamples (8 Newcastle, 9 Cambridge) with the two references fixed.

**Exact true-positive and false-positive decomposition.** For a given donor and type with $n$ true cells, let $t$ and $f$ be true and false positives, and $F(t, f) = 2t/(n + t + f)$. Denoting weighted by 1 and equal-weight by 0, averaging both replacement orders yields

$$D_t = \tfrac{1}{2} \sum_{j=0}^{1} \{F(t_1, f_j) - F(t_0, f_j)\}, \qquad D_f = \tfrac{1}{2} \sum_{j=0}^{1} \{F(t_j, f_1) - F(t_j, f_0)\},$$

which sum exactly to the change in F1. Multiplying by $100/(17 \times 5 \times K_d)$ and summing over evaluable types, seeds, and donors ($K_d$: evaluable rare types in donor $d$) produces donor-averaged contributions in pp; positive $D_f$ denotes gain from fewer false calls. Cell-level corrections and new errors start from true labels, whereas false calls count cells of other true types assigned to a given class (including wrong-to-other-wrong transitions).

### Supplementary Note S4 External implementations and scoring details

**Representations and readouts.** All configurations used five training seeds. Citations appear in the main reference list.

- **MaxFuse (`0.0.2`):** Official CITE-seq pipeline on full preprocessed RNA (2,000 HVG $\cup$ bridge) and all ADTs (`n_iters=3`, `wt=0.7`, `filter_prop=0.3`), reporting both `pivot` and `propagated` projections.
- **Seurat (`6.0.1`):** Shared-feature CCA anchors with either reference PCA (`pca`) or two-donor CCA integration (`integrated`); query `weight.reduction` used exact ADT PCA-30 (native reference normalization uses the selected gene subset library size).
- **GLUE (`scglue 0.5.2`):** Negative binomial RNA/ADT models (`latent=50`, `max_epochs=100`) across all four label/batch combinations (unsupervised, label, batch, label+batch).
- **scJoint:** Official binarization (`official`) and an adapted version using frozen reference-donor per-ADT CLR medians across 228 antibodies (`clr_med`); 20 epochs per stage, `k=30`.
- **Recent contrastive baselines (Hao reciprocal benchmark):** **BiCLUM** (retaining authors' BMCITE model, loss, and early stopping; replacing the original data loader to exclude cell-type annotations, using full-modality PCA-50/30, 189 shared slots, and exact cosine MNN $k = 500$, labeled adapted). **MMIHCL** (retaining authors' PBMC preprocessing, 1,000 epochs per stage, shared dual-branch hyperedge parameters, and one-to-one matching constraint). Both were verified on unequal-sized test batches (640 vs. 512 cells) and received only anonymized matrices and bridge indices.

**Intra-donor alignment and coarse annotation.** Hao disjoint tasks used the 19 frozen rare types intersected with query truth. Core scVouch averaged 0.3668 Rare-F1 versus 0.3436 for the donor-best external mean (+2.32 pp, supplementary one-sided exact $P = 0.078125$). Paired tasks scored cosine distances (strictly closer $= 1$, ties $= 1/2$), divided by $N - 1$, and averaged both directions; top-1 accuracy required no ties. Coarse L1 evaluation mapped L2 predictions post hoc using the held-out L2-to-L1 dictionary, retaining the last value for duplicate keys. Collision and unmapped-label counts were unavailable, so L1 results are conditional on this mapping.

**Scope and sensitivity.** The primary held-out Hao and Stephenson comparisons used fixed RNA references. Leaving out one Hao held-out donor at a time yielded scVouch-ST gains of 5.13–6.88 pp (Rare-F1) and 4.93–5.64 pp (Macro-F1). Protein-neighborhood and reference-count diagnostics used 10,000 bootstrap resamples, with voting experiments sharing 20 fixed reference draws. In correlation analyses, 191/317 blood pairs and 64/236 marrow pairs had scVouch-ST F1 $= 0$; ties used average ranks, so correlations reflect both detection and post-detection F1.

**Reference support and type composition.** In blood, dropping the three types with the largest voting dose-response (DC1, pDC, platelets) reduced the 1-to-7 gain to 0.64 pp. Separately, DC1, switched memory B, and DC3—selected from the original matched-edge comparison—contributed 1.24 pp of the total weighting gain; recomputing the denominator without them gave 0.50 pp. Both exclusions were informed by prior inspection, and the latter trio was prespecified for sensitivity checks in Rounds 1 and 2.

**Error-route accounting.** Per-class performance and error routes were computed from finalized predictions. Anchor destinations and weight allocations were analyzed using the corresponding anchor graphs and cell-type annotations after prediction finalization. False-call error routes summarize strictly off-diagonal misclassifications (708 non-diagonal truth-to-prediction pairs across the five paired seeds), excluding correct diagonal predictions.

### Supplementary Figures

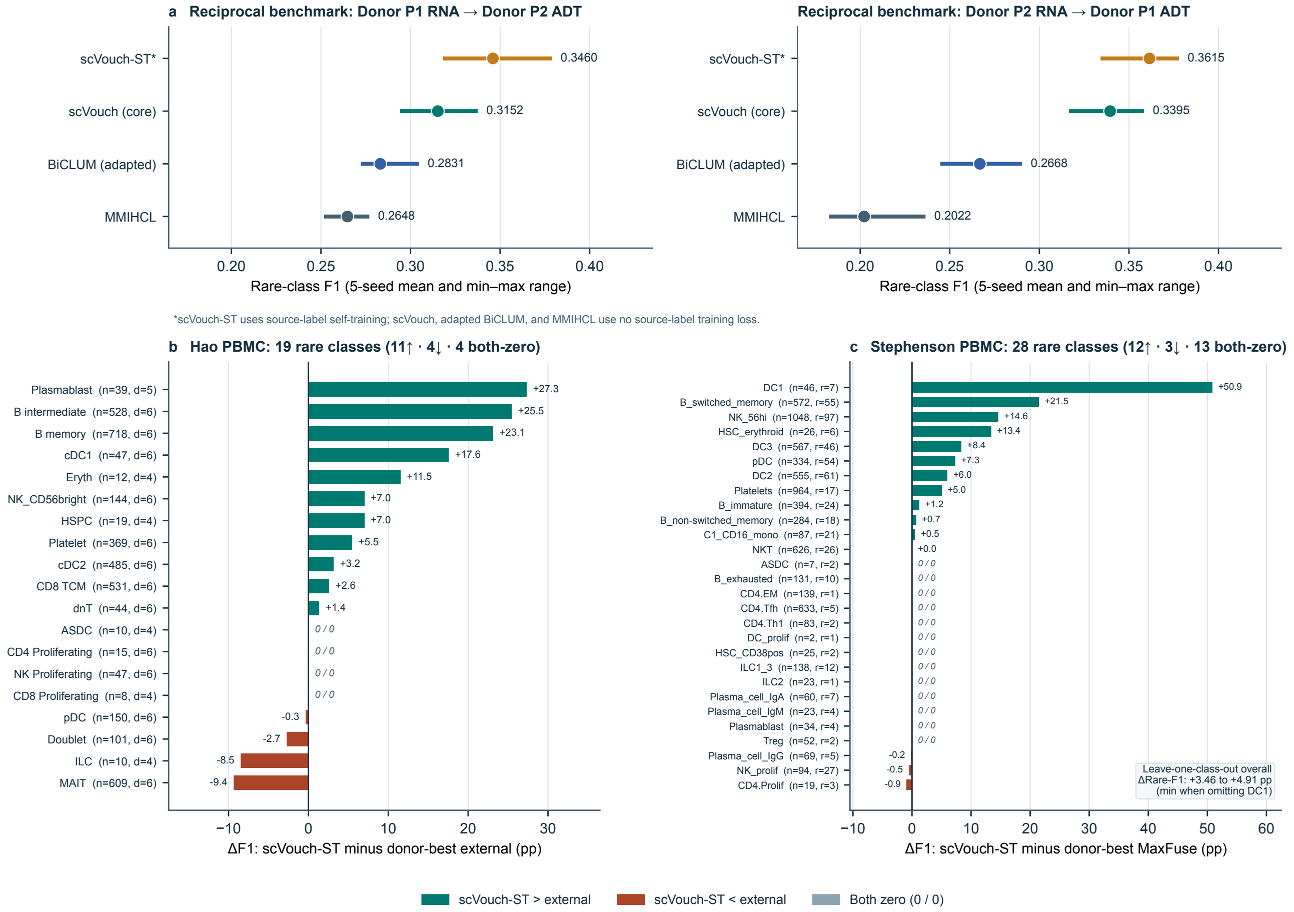


**Supplementary Figure S1:** Reciprocal comparison with recent contrastive baselines and per-class heterogeneity across blood studies. (a) Rare-F1 across five seeds on Hao P1↔P2 against adapted BiCLUM and MMIHCL under unified 15-NN readout. (b,c) Per-class F1 differences between scVouch-ST and donor-best external configurations across 19 rare classes in Hao and 28 rare classes in Stephenson.

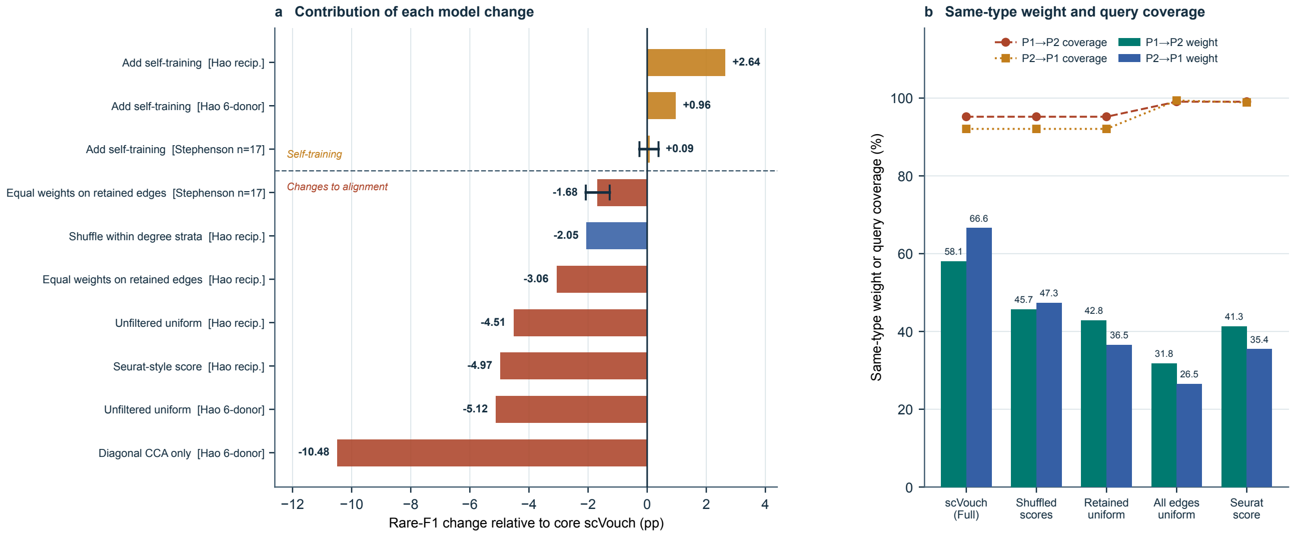


**Supplementary Figure S2:** Component ablations and anchor-graph diagnostics. (a) Rare-F1 changes relative to core scVouch across Hao held-out, Hao reciprocal, and Stephenson blood studies. Error bars on Stephenson rows show site-stratified 95% donor bootstrap intervals. (b) Weighted same-type anchor share on rare reference cells and direct rare query coverage across scoring rules in Hao P1↔P2.

### Supplementary Tables

In Supplementary Tables S1 and S2, cLISI reports $1-$ normalized cell-type local inverse Simpson index (neighborhood purity), and `balanced_iLISI` measures modality mixing after downsampling both modalities to equal size.

**Supplementary Table S1:** Complete cross-donor label transfer summary across **scVouch**, **scVouch-ST**, and all 10 external configurations on Hao PBMC Day 0 (6 held-out donors P3–P8, 5 seeds averaged per donor then equally weighted; unified cosine distance-weighted 15-NN readout).

| Method | Rare-F1 | Macro-F1 | Accuracy | cLISI | balanced_iLISI | Runtime (s) |
|---|---|---|---|---|---|---|
| **scVouch-ST** | **0.3962** | **0.5028** | **0.8343** | 0.9977 | 0.6379 | 13.99 |
| **scVouch** | 0.3866 | 0.4914 | 0.8193 | 0.9977 | 0.6899 | 13.89 |
| `MaxFuse` (propagated) | 0.3360 | 0.4502 | 0.8130 | 0.9952 | 0.6028 | 46.71 |
| `MaxFuse` (pivot) | 0.3311 | 0.4476 | 0.8148 | 0.9952 | 0.6413 | 38.04 |
| `Seurat v6` (integrated) | 0.2914 | 0.4193 | 0.7944 | 0.9955 | 0.0000 | 23.32 |
| `Seurat v6` (PCA) | 0.2856 | 0.4131 | 0.7909 | 0.9951 | 0.0000 | 16.03 |
| `GLUE` (Label+Batch) | 0.1090 | 0.1915 | 0.4664 | 0.9916 | 0.7832 | 370.24 |
| `GLUE` (Label) | 0.0906 | 0.1686 | 0.4295 | 0.9911 | 0.7542 | 381.30 |
| `GLUE` (Batch) | 0.0840 | 0.1725 | 0.4904 | 0.9807 | **0.8207** | 372.78 |
| `scJoint` (CLR-median) | 0.0644 | 0.2292 | 0.6999 | 0.9887 | 0.1243 | 9.67 |
| `GLUE` (unsupervised) | 0.0569 | 0.1533 | 0.4746 | 0.9787 | 0.7946 | 379.81 |
| `scJoint` (official) | 0.0047 | 0.0470 | 0.3555 | 0.9746 | 0.0000 | 9.49 |

**Supplementary Table S2:** Intra-donor label-free disjoint alignment (per-seed 50/50 RNA/ADT split) on Hao PBMC Day 0 (6 held-out donors P3–P8).

| Method | Accuracy | Macro-F1 | Rare-F1 | cLISI | balanced_iLISI | Runtime (s) |
|---|---|---|---|---|---|---|
| **scVouch** | 0.8649 | **0.4970** | **0.3668** | **0.9985** | 0.8157 | 4.46 |
| **scVouch-ST** (cluster-based) | 0.8649 | 0.4933 | 0.3612 | **0.9985** | 0.7988 | 4.93 |
| `MaxFuse` (propagated) | 0.8686 | 0.4747 | 0.3414 | 0.9948 | 0.8799 | 22.65 |
| `MaxFuse` (pivot) | **0.8697** | 0.4750 | 0.3402 | 0.9949 | **0.8817** | 10.56 |
| `Seurat v6` (PCA) | 0.8355 | 0.4175 | 0.2791 | 0.9961 | 0.0000 | 6.58 |
| `GLUE` (unsupervised) | 0.4758 | 0.1849 | 0.1122 | 0.9835 | 0.7663 | 130.86 |

**Supplementary Table S3:** Annotation granularity sensitivity (Hao `celltype.l1` and `celltype.l3` cross-donor Macro-F1; top) and unified 15-NN vs. native readout comparison for Seurat and scJoint (bottom).

| **(a) Supplementary L1 (coarse) and L3 (fine) cross-donor Macro-F1 (sorted by L3)** | | | | | |
|---|---|---|---|---|---|
| Method | L1 Macro-F1 | L3 Macro-F1 | Method | L1 Macro-F1 | L3 Macro-F1 |
| **scVouch-ST** | 0.8315 | **0.3023** | `scJoint` (CLR-median) | 0.6279 | 0.1243 |
| **scVouch** | 0.8225 | 0.2957 | `GLUE` (Label+Batch) | 0.5004 | 0.1075 |
| `MaxFuse` (propagated) | 0.8521 | 0.2704 | `GLUE` (Batch) | 0.4998 | 0.0985 |
| `MaxFuse` (pivot) | **0.8543** | 0.2681 | `GLUE` (Label) | 0.4791 | 0.0946 |
| `Seurat v6` (integrated) | 0.8341 | 0.2323 | `GLUE` (unsupervised) | 0.5043 | 0.0866 |
| `Seurat v6` (PCA) | 0.8344 | 0.2261 | `scJoint` (official) | 0.1885 | 0.0248 |
| **(b) Unified 15-NN vs. native predictions (L2 cross-donor, excluded from primary envelope)** | | | | | |
| Method | Unif. Acc | Nat. Acc | Unif. Macro | Nat. Macro | Unif. / Nat. Rare |
| `Seurat v6` (integrated) | 0.7944 | 0.7952 | 0.4193 | 0.4263 | 0.2914 / 0.3133 |
| `Seurat v6` (PCA) | 0.7909 | 0.7952 | 0.4131 | 0.4263 | 0.2856 / 0.3133 |
| `scJoint` (official) | 0.3555 | 0.3585 | 0.0470 | 0.0475 | 0.0047 / 0.0037 |
| `scJoint` (CLR-median) | 0.6999 | 0.6967 | 0.2292 | 0.2167 | 0.0644 / 0.0472 |

*Note:* L1 Macro-F1 maps predicted L2 labels to L1 via a post-evaluation dictionary (unused during L2 prediction). L3 scores re-run label transfer on the learned embeddings at L3 granularity.

**Supplementary Table S4:** Per-donor results on Hao PBMC Day 0 (P3–P8). The strongest external configuration is chosen separately per donor and metric. R and M denote Rare-F1 and Macro-F1. Differences are in percentage points for scVouch-ST (ST). MF denotes MaxFuse. The last two columns are runtime ratios.

| Donor | Core R | ST R | Ext. R | $\Delta$R | ST M | Ext. M | $\Delta$M | FOSCTTM (ST/Ext.) | GLUE/ST | MF/ST |
|---|---|---|---|---|---|---|---|---|---|---|
| P3 | 0.4088 | 0.4138 | 0.3499 (prop.) | +6.39 | 0.5050 | 0.4469 | +5.81 | 0.0521 / 0.0787 | 23.33× | 2.57× |
| P4 | 0.3834 | 0.3897 | 0.3427 (prop.) | +4.70 | 0.4837 | 0.4392 | +4.45 | 0.0587 / 0.1038 | 22.89× | 2.61× |
| P5 | 0.3803 | 0.3891 | 0.2910 (pivot) | +9.81 | 0.5016 | 0.4383 | +6.33 | 0.0581 / 0.0847 | 30.06× | 2.50× |
| P6 | 0.3594 | 0.3702 | 0.3217 (pivot) | +4.84 | 0.4692 | 0.4176 | +5.16 | 0.0634 / 0.0914 | 23.27× | 3.02× |
| P7 | 0.4100 | 0.4283 | 0.3421 (prop.) | +8.63 | 0.5413 | 0.4769 | +6.44 | 0.0547 / 0.0820 | 22.84× | 2.74× |
| P8 | 0.3774 | 0.3859 | 0.3752 (prop.) | +1.08 | 0.5158 | 0.4868 | +2.90 | 0.0639 / 0.0947 | 25.38× | 2.92× |
| Mean/Med | 0.3866 | **0.3962** | 0.3371 | +5.91 | **0.5028** | 0.4509 | +5.18 | 0.0585 / 0.0892 | **23.30**× | 2.68× |

**Supplementary Table S5:** Direction-specific results on the Hao two-donor reciprocal benchmark against adapted BiCLUM and MMIHCL (Donors P1↔P2, 5 seeds each, unified 15-NN readout). Pooled-19 uses the fixed rare-class list from both reference donors combined.

| Direction | Method | Rare-F1 | Macro-F1 | Pooled-19 F1 | Accuracy |
|---|---|---|---|---|---|
| P1 → P2 | **scVouch** | 0.3152 | 0.4625 | 0.3275 | 0.7887 |
| P1 → P2 | `BiCLUM` (adapted) | 0.2831 | 0.4246 | 0.2764 | 0.7661 |
| P1 → P2 | `MMIHCL` | 0.2648 | 0.4401 | 0.2800 | 0.8125 |
| P1 → P2 | `scVouch-ST` | 0.3460 | 0.4907 | 0.3631 | 0.8213 |
| P2 → P1 | **scVouch** | 0.3395 | 0.4606 | 0.3089 | 0.8199 |
| P2 → P1 | `BiCLUM` (adapted) | 0.2668 | 0.3986 | 0.2291 | 0.7432 |
| P2 → P1 | `MMIHCL` | 0.2022 | 0.3727 | 0.1664 | 0.7818 |
| P2 → P1 | `scVouch-ST` | 0.3615 | 0.4732 | 0.3213 | 0.8342 |

**Supplementary Table S6:** Stephenson healthy PBMC independent cohort: (a) per-donor Rare-F1 across all 17 included query donors and (b) prespecified case-study cell types.

**(a) Per-donor Rare-F1 (5-seed means; N05 and N06 excluded pre-training due to ADT dropout)**

| Donor | Site | Cells | MF selected | Equal weights | **scVouch** | **scVouch-ST** | MF pivot | MF prop | ST−best (pp) |
|---|---|---|---|---|---|---|---|---|---|
| N01 | Ncl | 3,217 | pivot | 0.1340 | 0.1600 | 0.1560 | 0.0619 | 0.0588 | +9.40 |
| N02 | Ncl | 2,223 | pivot | 0.1533 | 0.1781 | 0.1854 | 0.1316 | 0.1263 | +5.37 |
| N03 | Ncl | 5,000 | propagated | 0.1297 | 0.1404 | 0.1380 | 0.0880 | 0.0897 | +4.83 |
| N04 | Ncl | 4,316 | propagated | 0.1508 | 0.1831 | 0.1830 | 0.1307 | 0.1341 | +4.89 |
| N07 | Ncl | 5,000 | pivot | 0.1853 | 0.2054 | 0.2028 | 0.1442 | 0.1397 | +5.87 |
| N08 | Ncl | 5,000 | propagated | 0.1232 | 0.1377 | 0.1405 | 0.1013 | 0.1026 | +3.79 |
| N09 | Ncl | 5,000 | propagated | 0.1451 | 0.1487 | 0.1480 | 0.0885 | 0.0906 | +5.75 |
| N10 | Ncl | 5,000 | pivot | 0.1222 | 0.1334 | 0.1218 | 0.0880 | 0.0863 | +3.38 |
| C01 | Cam | 5,000 | propagated | 0.0777 | 0.0859 | 0.0971 | 0.0342 | 0.0362 | +6.09 |
| C02 | Cam | 1,905 | pivot | 0.1476 | 0.1701 | 0.1747 | 0.1410 | 0.1271 | +3.37 |
| C03 | Cam | 1,940 | propagated | 0.1229 | 0.1443 | 0.1277 | 0.1257 | 0.1337 | −0.60 |
| C04 | Cam | 2,924 | propagated | 0.0804 | 0.1041 | 0.1147 | 0.0671 | 0.0713 | +4.34 |
| C05 | Cam | 2,622 | pivot | 0.2065 | 0.2051 | 0.2091 | 0.1832 | 0.1786 | +2.59 |
| C06 | Cam | 1,466 | pivot | 0.1334 | 0.1522 | 0.1601 | 0.0973 | 0.0893 | +6.28 |
| C07 | Cam | 3,408 | pivot | 0.1414 | 0.1643 | 0.1630 | 0.1020 | 0.1010 | +6.10 |
| C08 | Cam | 1,719 | pivot | 0.1104 | 0.1277 | 0.1272 | 0.0904 | 0.0880 | +3.67 |
| C09 | Cam | 2,958 | propagated | 0.1533 | 0.1624 | 0.1686 | 0.1240 | 0.1254 | +4.32 |

**(b) Prespecified case-study cell types (averaged equally over donors containing each class)**

| Site | Label | Ref. cells | Donors | Query cells | Equal weights | **scVouch** | **scVouch-ST** | MF pivot | MF prop |
|---|---|---|---|---|---|---|---|---|---|
| All | `DC2` | 61 | 17 | 555 | 0.5142 | 0.5307 | 0.5293 | 0.4647 | 0.4608 |
| All | `Plasmablast` | 4 | 13 | 34 | 0.0000 | 0.0000 | 0.0000 | 0.0000 | 0.0000 |
| All | `MAIT` (non-rare) | 154 | 17 | 2,169 | 0.2839 | 0.3148 | 0.3507 | 0.2755 | 0.2814 |

**Supplementary Table S7:** Post-hoc anchor-topology diagnostics for the anchor comparison on the Hao two-donor reciprocal benchmark. Coverage (rare reference and query cells) and weighted same-type shares (all or rare reference cells) are percentages. Effective degree refers to rare reference cells.

| Direction | Scoring rule | Kept Edges | Ref. cov. | Query cov. | Eff. degree | All purity | Rare purity |
|---|---|---|---|---|---|---|---|
| P1 → P2 | **scVouch** | 39,897 | 96.63 | 95.21 | 7.52 | **71.59** | **58.06** |
| P1 → P2 | Degree-shuffle | 39,897 | 96.63 | 95.21 | 4.70 | 67.17 | 45.70 |
| P1 → P2 | Binary uniform | 39,897 | 96.63 | 95.21 | 8.56 | 66.92 | 42.83 |
| P1 → P2 | Unfiltered all | 55,607 | 100.00 | 99.07 | 11.86 | 54.70 | 31.76 |
| P1 → P2 | Seurat-style score | 54,507 | 99.82 | 99.07 | 10.53 | 56.82 | 41.32 |
| P2 → P1 | **scVouch** | 40,031 | 96.25 | 92.08 | 6.73 | **76.91** | **66.57** |
| P2 → P1 | Degree-shuffle | 40,031 | 96.25 | 92.08 | 4.81 | 70.12 | 47.32 |
| P2 → P1 | Binary uniform | 40,031 | 96.25 | 92.08 | 7.93 | 69.18 | 36.54 |
| P2 → P1 | Unfiltered all | 55,831 | 99.69 | 99.38 | 11.57 | 55.33 | 26.48 |
| P2 → P1 | Seurat-style score | 54,702 | 99.53 | 98.89 | 9.92 | 57.62 | 35.44 |

**Supplementary Table S8:** Within-donor partial Spearman correlations with type-specific F1. Entries show donor means and 95% resampling intervals. The marrow intervals describe four overlapping reference folds. Both cell counts are controlled throughout.

| Measure or sensitivity analysis | Blood ($n = 17$) | Marrow ($n = 4$) |
| --- | ---: | ---: |
| Enrichment, 15 neighbors | 0.523 [0.442, 0.599] | 0.572 [0.553, 0.596] |
| 5 neighbors | 0.580 [0.507, 0.651] | 0.518 [0.493, 0.542] |
| 30 neighbors | 0.496 [0.423, 0.566] | 0.561 [0.553, 0.567] |
| Core scVouch F1 | 0.497 [0.407, 0.578] | 0.581 [0.559, 0.599] |
| Equal-weight F1 | 0.474 [0.396, 0.549] | — |
| MaxFuse pivot F1 | 0.451 [0.374, 0.524] | — |
| MaxFuse propagated F1 | 0.451 [0.366, 0.533] | — |
| Weighting gain (core − equal) | 0.139 [0.040, 0.234] | — |
| Exclude focal types | 0.498 [0.429, 0.561] | 0.570 [0.526, 0.614] |
| Other donors as neighbors | 0.542 [0.498, 0.587] | 0.528 [0.418, 0.631] |
| Enrichment adjusted for score | 0.460 [0.373, 0.547] | 0.524 [0.496, 0.564] |
| Mean candidate score | 0.264 [0.174, 0.347] | 0.338 [0.237, 0.431] |
| Score adjusted for enrichment | 0.051 [−0.029, 0.135] | 0.209 [0.111, 0.327] |

The main analyses include 317 and 236 donor–type pairs. Equal-weight, MaxFuse, and weighting-gain rows were evaluated on the same 317 blood pairs (all 17 donors positive for equal-weight and MaxFuse; 12/17 positive for weighting gain). Excluding DC1 and IgA plasma in blood or cDC1 and both plasma types in marrow leaves 294 and 224 pairs. Using other donors as neighbors allows singletons (372 and 246 pairs). Score comparisons use the same pairs as the main analyses.

**Supplementary Table S9:** Where marrow plasma cell (PC) anchors lead. Each pair of counts gives all candidate edges and those with positive scores. Background is the frequency of naive B cells among query cells. Percentages are averaged across donors.

| | All PC edges | PC to naive B | Weight share (%) | | Background |
| --- | ---: | ---: | ---: | ---: | ---: |
| Donor | All / positive | All / positive | To naive B | To PC | Naive B (%) |
| B1 | 329 / 194 | 1 / 0 | 0 | 89.68 | 1.09 |
| B2 | 322 / 200 | 1 / 0 | 0 | 32.46 | 0.32 |
| B3 | 209 / 136 | 0 / 0 | 0 | 64.25 | 0.12 |
| B4 | 396 / 316 | 0 / 0 | 0 | 99.88 | 0.38 |
| Total or mean | 1,256 / 846 | 2 / 0 | 0 | 71.57 | 0.48 |

**Supplementary Table S10:** Changes relative to core scVouch in percentage points (pp). Counts show runs or donors with a change in the indicated direction. Intervals are 95% donor bootstrap intervals for Rare-F1.

| Variant | Study | Rare-F1 | $\Delta$Rare | $\Delta$Macro | Direction or interval |
| --- | --- | ---: | ---: | ---: | --- |
| All edges, equal | Hao held-out | 0.3354 | −5.12 | −5.28 | 6/6 lower |
| Diagonal CCA only | Hao held-out | 0.2818 | −10.48 | −10.04 | 6/6 lower |
| All edges, equal | Hao reciprocal | 0.2823 | −4.51 | −4.31 | 10/10 lower |
| Kept edges, equal | Hao reciprocal | 0.2967 | −3.06 | −2.37 | 10/10 lower |
| Shuffled scores | Hao reciprocal | 0.3069 | −2.05 | −1.68 | 9/10 lower |
| Seurat-style scores | Hao reciprocal | 0.2777 | −4.97 | −4.48 | 10/10 lower |
| Kept edges, equal | Stephenson | 0.1363 | −1.68 | −1.92 | 16/17 [−2.08, −1.27] |
| scVouch-ST | Hao held-out | 0.3962 | +0.96 | +1.13 | 6/6 higher |
| scVouch-ST | Hao reciprocal | 0.3537 | +2.64 | +2.04 | 2/2 directions higher |
| scVouch-ST | Stephenson | 0.1540 | +0.09 | +0.37 | 8/17 [−0.26, +0.38] |

The core Rare-F1 means are 0.3866 (Hao held-out), 0.3274 (Hao reciprocal) and 0.1531 (Stephenson). The ten reciprocal runs represent two directions and five seeds, with only two biological donors. Comparing equal and continuous weights on kept edges isolates weighting. The all-edge contrast also changes pruning. CCA alone removes representation learning.

**Supplementary Table S11:** Ranking and node-total controls in Stephenson blood. Effects are mean paired differences in percentage points over 17 donors. Site columns give means in Newcastle and Cambridge. Positive counts refer to donors.

| Contrast | Mean [95% interval] | Ncl | Cam | Positive | Holm $P$ |
| --- | --- | --- | --- | --- | --- |
| *Ranking analysis, Rare-F1* | | | | | |
| Core − projection | +1.261 [0.884, 1.654] | 1.642 | 0.922 | 15 | — |
| Core − RNA to ADT | −0.087 [−0.299, 0.086] | −0.035 | −0.133 | 7 | 1.000 |
| Core − ADT to RNA | +0.048 [−0.192, 0.303] | −0.106 | 0.185 | 8 | 1.000 |
| Core − fixed shuffle | +0.243 [0.038, 0.455] | 0.204 | 0.277 | 13 | 0.147 |
| *Node-total analysis, three prespecified contrasts* | | | | | |
| High − low (accuracy gain) | +2.026 [−0.569, 4.818] | 2.293 | 1.788 | 11 | 0.332 |
| ME − equal (Rare-F1) | +1.456 [1.114, 1.779] | 1.667 | 1.268 | 17 | $< 0.001$ |
| Core − ME (Rare-F1) | +0.226 [0.086, 0.369] | 0.123 | 0.318 | 13 | 0.098 |
| *Descriptive comparisons, Rare-F1* | | | | | |
| Core − equal | +1.682 [1.269, 2.077] | 1.790 | 1.585 | 16 | — |
| Projection − equal | +0.421 [−0.031, 0.895] | 0.148 | 0.663 | 10 | — |
| RNA totals − equal | +0.812 [0.497, 1.170] | 0.801 | 0.821 | 15 | — |
| ADT totals − equal | +0.745 [0.331, 1.170] | 0.245 | 1.190 | 13 | — |
| RNA − ADT totals | +0.066 [−0.253, 0.396] | 0.556 | −0.368 | 9 | — |
| Core − new shuffle | +0.471 [0.244, 0.719] | 0.657 | 0.305 | 16 | — |

Core denotes scVouch without self-training. RNA to ADT and ADT to RNA refer to neighborhood mapping for ranking, with label transfer always from RNA to ADT. ME uses both sets of totals. Shuffled weights were rescaled to recover the original totals after shuffling once per donor or independently for each seed. The projection contrast used an interval and site consistency rule. Holm adjustment covered the three remaining ranking contrasts and, separately, the three node-total tests. A mean interval and a sign test assess different features of the paired distribution.

**Supplementary Table S12:** Types with the largest absolute contributions to the Rare-F1 difference between scVouch and equal weighting. Recall pools cells and seeds. Up and down count distinct cells with more or fewer correct predictions over five seeds.

| Type | RNA | ADT | Equal (%) | Core (%) | Up | Down | Contribution (pp) |
| --- | --- | --- | --- | --- | --- | --- | --- |
| DC1 | 7 | 46 | 26.96 | 51.74 | 26 | 5 | +0.693 |
| Switched memory B | 55 | 572 | 43.08 | 45.87 | 149 | 107 | +0.293 |
| DC3 | 46 | 567 | 26.42 | 30.83 | 144 | 75 | +0.255 |
| HSC erythroid | 6 | 26 | 50.00 | 49.23 | 1 | 2 | +0.198 |
| NK 56hi | 97 | 1,048 | 39.31 | 41.60 | 152 | 82 | +0.171 |
| Unswitched memory B | 18 | 284 | 1.62 | 0.28 | 3 | 19 | −0.085 |
| DC2 | 61 | 555 | 69.98 | 70.27 | 97 | 91 | +0.080 |
| Immature B | 24 | 394 | 0.15 | 0.56 | 8 | 2 | +0.053 |

The eight rows are ordered by absolute contribution. All 28 types enter the estimate. The 12 types with one to five RNA cells accounted for 1,109 query cells and no correct calls in either model. The accompanying machine-readable tables provide all 28 contributions and error routes.

**Supplementary Table S13:** Paired prediction changes among 7,035 rare query cells in Stephenson blood. Each block partitions the same cells. Corrections and new errors count paired predictions across five seeds per cell.

| Query stratum | Cells | Corrections | New errors | Net gain (pp) |
| --- | ---: | ---: | ---: | ---: |
| High mean incident weight | 3,222 | 802 | 513 | +1.79 |
| Low mean incident weight | 3,453 | 472 | 362 | +0.64 |
| No retained edge | 360 | 82 | 47 | +1.94 |
| Same-type RNA anchor present | 3,305 | 1,039 | 639 | +2.42 |
| Only other-type RNA anchors | 3,370 | 235 | 236 | −0.01 |
| No retained edge | 360 | 82 | 47 | +1.94 |
| No same-type ADT neighbors | 1,665 | 66 | 99 | −0.40 |
| 1–7 same-type ADT neighbors | 3,669 | 810 | 587 | +1.22 |
| 8–15 same-type ADT neighbors | 1,701 | 480 | 236 | +2.87 |
| All rare query cells | 7,035 | 1,356 | 922 | +1.23 |

Rates in this table use all cells in each group. The prespecified comparison in Supplementary Table S11 instead matches cell types within donors and averages over types before donors. An isolated cell can change its prediction because cells share the same trained encoders.

**Post hoc within-donor matched contrasts.** After examining the pooled strata above, we compared pairs of groups strictly within donor–type combinations containing cells in both groups, averaging net accuracy-gain differences by type then donor. Cells with at least one same-type RNA anchor exceeded those with only other-type anchors by 2.45 pp (95% CI 0.98–3.99, 205 pairs). Cells with 8–15 same-type ADT neighbors exceeded those with zero by 6.63 pp (CI 3.63–9.53, 69 pairs), and by 6.12 pp (CI 2.60–9.65, 52 pairs) after omitting DC1, switched memory B, and DC3. Intermediate contrasts were 1.31 pp (1–7 versus 0) and 5.11 pp (8–15 versus 1–7). Because overlapping type sets differ across contrasts, these differences are not additive. All four comparisons are exploratory and unadjusted.

**Error routes.** Across five paired seeds, DC3-to-DC2 miscalls showed 222 corrections and 118 new errors; NK 56hi-to-NK 16hi showed 269 corrections and 139 new errors. Misclassifications of switched and unswitched memory B cells as naive B cells showed 262 and 1 corrections versus 211 and 21 new errors, respectively. Paired decisions share cells and donors and are not independent replicates.
